# Open and stalled structures of a Type IV secretion system reveal a mechanism for effector translocation

**DOI:** 10.64898/2026.12.08.772242

**Authors:** Doulin Shepherd, Manasi Mudaliyar, Matthew Johnson, Ananya Nayak, Tomoe Kitao, Jagannath Mondal, Debnath Ghosal

## Abstract

Type IV secretion systems (T4SSs) are large macromolecular complexes that mediate virulence and horizontal gene transfer in many bacterial pathogens, yet the structural basis of substrate translocation remains unresolved. Here, we developed a system to activate effector secretion by the *Legionella pneumophila* T4SS without host internalisation, enabling direct visualisation of the secretion apparatus in its active state. Combining biochemistry, in situ cryo-electron tomography (cryo-ET), subtomogram averaging (STA), and molecular dynamics simulations, we reveal structural rearrangements of the T4SS during active translocation. Activation of the T4SS induces coordinated conformational changes throughout the complex, including a backward tilt of the dome arches, a downward tilt of the outer membrane complex, opening of a 4-nm outer membrane pore, and lateral contraction of the periplasmic ring lumen coupled to displacement of the IcmX central plug. To obtain further insights into the translocation mechanism and structural intermediates, we stalled secretion using a “poison-domain”-containing effector, revealing a possible tripartite (DotO, DotB, and DotL) ATPase assembly. This structure indicates that the ATPase complex adopts a dynamic three-layered stack arrangement, coordinating substrate recruitment and translocation. Together, our findings define a structural mechanism of T4SS activation and effector delivery, providing a mechanistic framework for a conserved secretion strategy used by several bacterial pathogens.

## Introduction

Type IV secretion systems (T4SSs) constitute a broad superfamily of large macromolecular complexes found in Gram-negative and Gram-positive bacteria, as well as archaea. They enable the export of DNA and effector proteins across the bacterial cell envelope into the extracellular environment or directly into target cells, underpinning their importance in horizontal gene transfer and bacterial pathogenesis. T4SSs are broadly classified into two major lineages: type IVA secretion systems (T4ASSs), typified by the VirB4/D4 system in *Agrobacterium tumefaciens,* and type IVB secretion systems (T4BSSs), represented by the Defective Organelle Trafficking/Intracellular Multiplication (Dot/Icm) system in *Legionella pneumophila* (*1–4*).

Recent cryo-electron microscopy single-particle analysis (cryo-EM SPA) and cryo-electron tomography (cryo-ET) studies have elucidated the overall architecture and molecular organisation of different T4SSs, both from purified subcomplexes and *in situ* within their native cellular context (*5–14*). These studies revealed that the VirB4/D4-type T4ASS is organised into five major structural modules: extracellular pilus, outer membrane complex (OMC), stalk, arches, and inner membrane complex (IMC) (*15–17*). In contrast, the more structurally complex *L*egionella T4BSS is composed of OMC, periplasmic ring (PR), secretion channel, and IMC (*4*, *18–21*).

Despite advances in structural studies of different T4SSs, all currently available structures capture these machines in their inactive or closed conformations. Consequently, the structural transitions associated with activation and effector translocation remain largely unresolved. Key mechanistic steps, such as how substrate is gated through the secretion systems during active translocation, and how the cytoplasmic ATPases couple to the periplasmic complexes during secretion, are poorly understood. A major obstacle in capturing active secretion intermediates is the absence of ways that could reliably induce T4SSs into an open or secretion-competent state. As a result, structural characterisation of active and substrate-engaged states relies on visualisation of the secretion machine directly *in situ* during active host engagement and effector delivery.

Here, we visualised the *L. pneumophila* T4SS (hereafter *Lp*T4SS) *in situ* during active secretion. Using a system that facilitates tight host interaction without bacterial internalisation, combined with *in situ* structural biology, we identified several large-scale conformational changes across the complex. These conformational changes included the formation of an outer membrane pore and substantial structural rearrangements of the OMC, PR, and channel region. To investigate the cytoplasmic ATPases, we stalled secretion with a poison-domain-containing effector, which revealed an ordered, three-layered ATPase stack composed of DotO, DotB, and the coupling complex protein DotL. Together, our findings provide new insight into the mechanisms of periplasmic gating, ATPase assembly, and substrate transfer during *LpT4SS* secretion.

## Results

### A mimetic system activates the *Lp*T4SS without host-cell internalisation

Direct host engagement and internalisation are required to activate the *Lp*T4SS; however, the thickness of eukaryotic cells limits direct visualisation of actively secreting *Lp*T4SSs by cryo-electron tomography (cryo-ET), necessitating sample thinning by focused ion beam (FIB) milling. Consequently, investigation of the structural basis of substrate translocation through the T4SS has remained challenging. To overcome this, we developed a mimetic “host-adhesion-without-internalisation” (HAWI) system that activates the *Lp*T4SS while retaining the bacteria at the macrophage periphery, enabling direct, high-throughput imaging by cryo-ET without FIB milling.

Immortalised bone marrow–derived macrophages (iBMDMs) were seeded onto functionalised EM grids at a density of 1-2 macrophages per grid square. Prior to infection, *L*. *pneumophila* Lp02 cells were opsonised with anti-LPS antibodies, and iBMDMs were treated with cytochalasin D to inhibit actin polymerisation. This promoted tight *Legionella*-macrophage association through antibody–Fc receptor interaction while suppressing phagocytosis by disrupting the actin cytoskeleton, thereby tethering bacteria with actively secreting *Lp*T4SS to the macrophage periphery without internalisation. Differential membrane staining confirmed that, under HAWI conditions, associated bacteria remained extracellular (Figure 1A).

**Figure 1.**
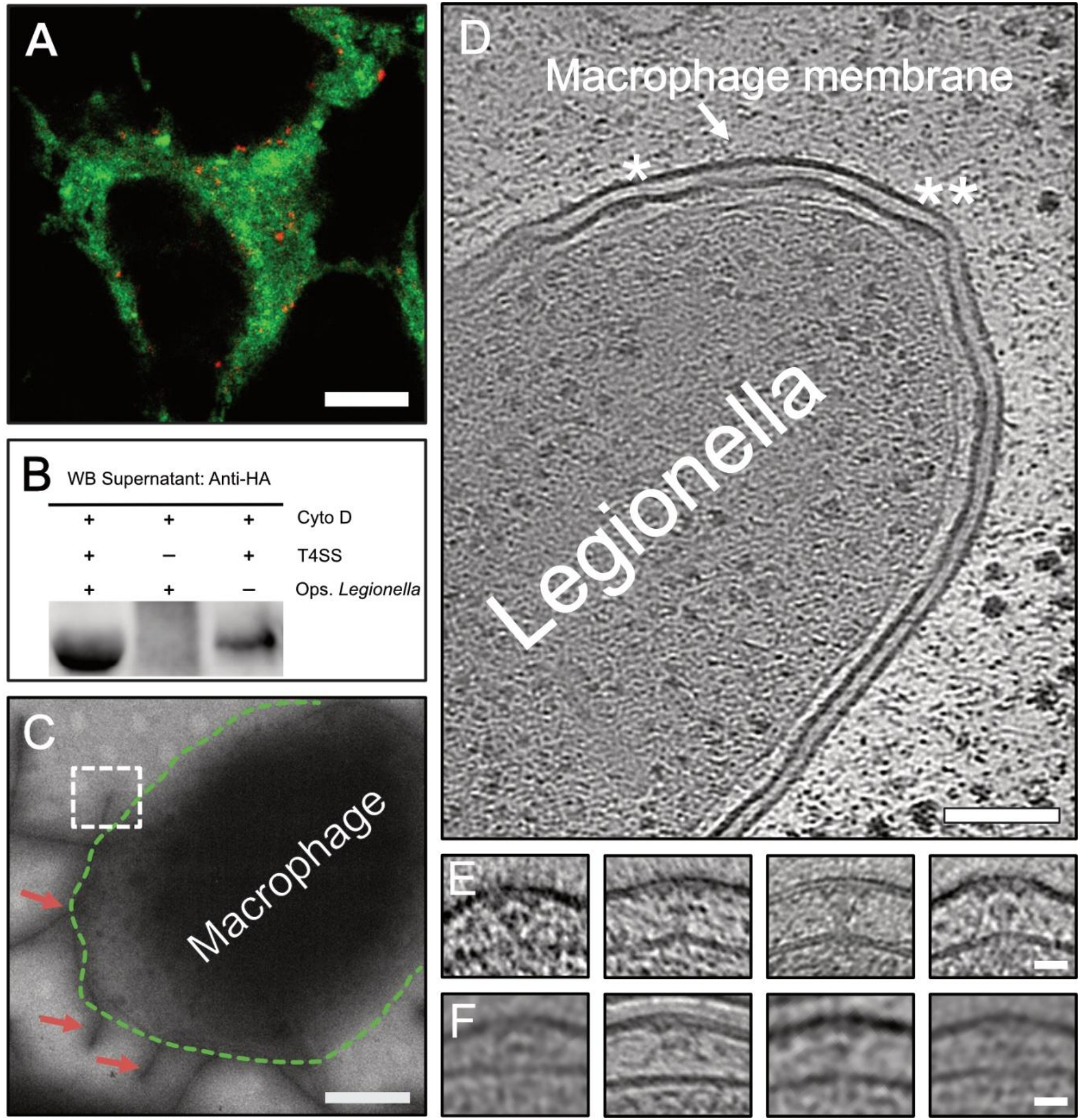
HAWI Cryo-ET reveals Legionella–macrophage contacts. **(A)** Fluorescence image of a macrophage (green) surrounded by L. pneumophila (Red); non-overlapping signals confirm bacteria remain extracellular. **(B)** Immunoblot against RalF using an HA-tagged antibody shows effector secretion into the medium under HAWI conditions. **(C)** Cryo-EM micrograph of the HAWI sample showing Legionella attached to the macrophage periphery (red arrows). **(D)** Tomographic slice of a contact site with multiple LpT4SS machines in the periplasmic space of Legionella. Secretion systems are marked with asterisks **(E)** Four representative LpT4SS complexes from axenic culture. **(F)** Four representative complexes from Legionella–macrophage interfaces as in D. Scale bars: A–B, 5 µm; D, 100 nm; E–F, 20 nm.

Extracellular effector protein secretion was assessed via immunoblotting the cell culture supernatants 3 hours post-infection for the early-stage effector protein RalF. Densitometric analysis indicated a 4-fold increase in the extracellular RalF signal under HAWI conditions relative to non-opsonised, cytochalasin D-treated controls (Figure 1B). RalF was not detected in supernatants from *Δ*dotA strains with non-functional *Lp*T4SS under identical conditions, indicating that the presence of extracellular RalF was due to active secretion rather than bacterial lysis, consistent with previous reports (*22*). Therefore, we concluded that the HAWI system bypassed the phagocytosis requirement for *Lp*T4SS activation while preserving interactions at the periphery of the macrophages, a configuration suitable for direct cryo-ET imaging.

*Lp*T4SS complexes localise to bacterial poles (*23*, *24*), so data acquisition was focused on these regions. Tilt series were collected from 400 *L*. *pneumophila* cell poles, including poles directly contacting the macrophage membrane and distal poles away from the macrophage (Figure 1C; red arrows).

In reconstructed tomograms, *Lp*T4SS complexes appeared as inverted-cone- or “Wi-Fi-icon”-shaped, envelope-spanning densities, often associated with a local bulge in the outer membrane (Figure 1D; white asterisks). We observed an average of 5.0 ± 3.4 complexes per cell pole using a random subset of tomograms (n = 130) under infection conditions, compared to 6.7 ± 3.6 complexes per pole in axenic controls (n = 130) (Supplementary Figure 2). Individual complexes visualised under infection conditions displayed three notable structural features compared to the axenic controls: (i) an approximately 6 nm axial height reduction, (ii) a 10° downward tilt of OMC arms toward the inner membrane, and (iii) widening of the periplasmic ring (Figure 1E – F). Together, these observations suggested that axial contraction and structural remodelling of the *Lp*T4SS are linked to host-cell engagement.

### Structural rearrangement of the *Lp*T4SS upon activation

To characterise the conformational changes of the *Lp*T4SS under HAWI conditions, we generated a subtomogram average (STA) of the entire complex from 1914 particles manually picked across 398 tomograms, yielding an initial consensus reconstruction at 14 Å resolution (FSC_0.143_) (Supplementary Figure 3). The initial reconstruction resolved all periplasm-spanning subassemblies of the *Lp*T4SS, including the outer membrane complex (OMC), periplasmic ring (PR), plug, and channel (*4*, *12*, *19*). However, density corresponding to the ATPase complex was not resolved (Supplementary Figure 3).

Reasoning that activation of the *Lp*T4SS would require conformational changes in the dome to facilitate substrate translocation, we conducted focused classification of the dome region of the OMC and separated particles into two interpretable conformations: the canonical closed dome (Inf-dome-IV, 53%) (*19*, *23*) and an open dome with a 4 nm wide pore (Inf-dome-I, 14%). The two additional classes (Inf-dome-II, 13%; Inf-dome-III, 20%) resulted in poor reconstructions on focused alignment and were not analysed further (Supplementary Figure 4).

Using Inf-dome-IV alignment values as a starting point, we applied symmetry-breaking and focused alignment of the *Lp*T4SS subcomplexes using their known symmetries (*10*, *12*, *18*, *21*). The alignment of these subassemblies yielded higher-resolution reconstructions of the dome (C16, 6.8 Å), OMC (C13, 10.4 Å), PR (C18, 9.1 Å), channel (C5, 8.5 Å), and ATPase complex (C6, 26 Å) (Figure 2A; Supplementary Figure 5). Combining these models, we obtained a composite map of the inactive *Lp*T4SS complex, hereafter referred to as inactive *Lp*T4SS. This method preserved the native symmetry mismatches present in the complex (Figure 2A-D).

**Figure 2.**
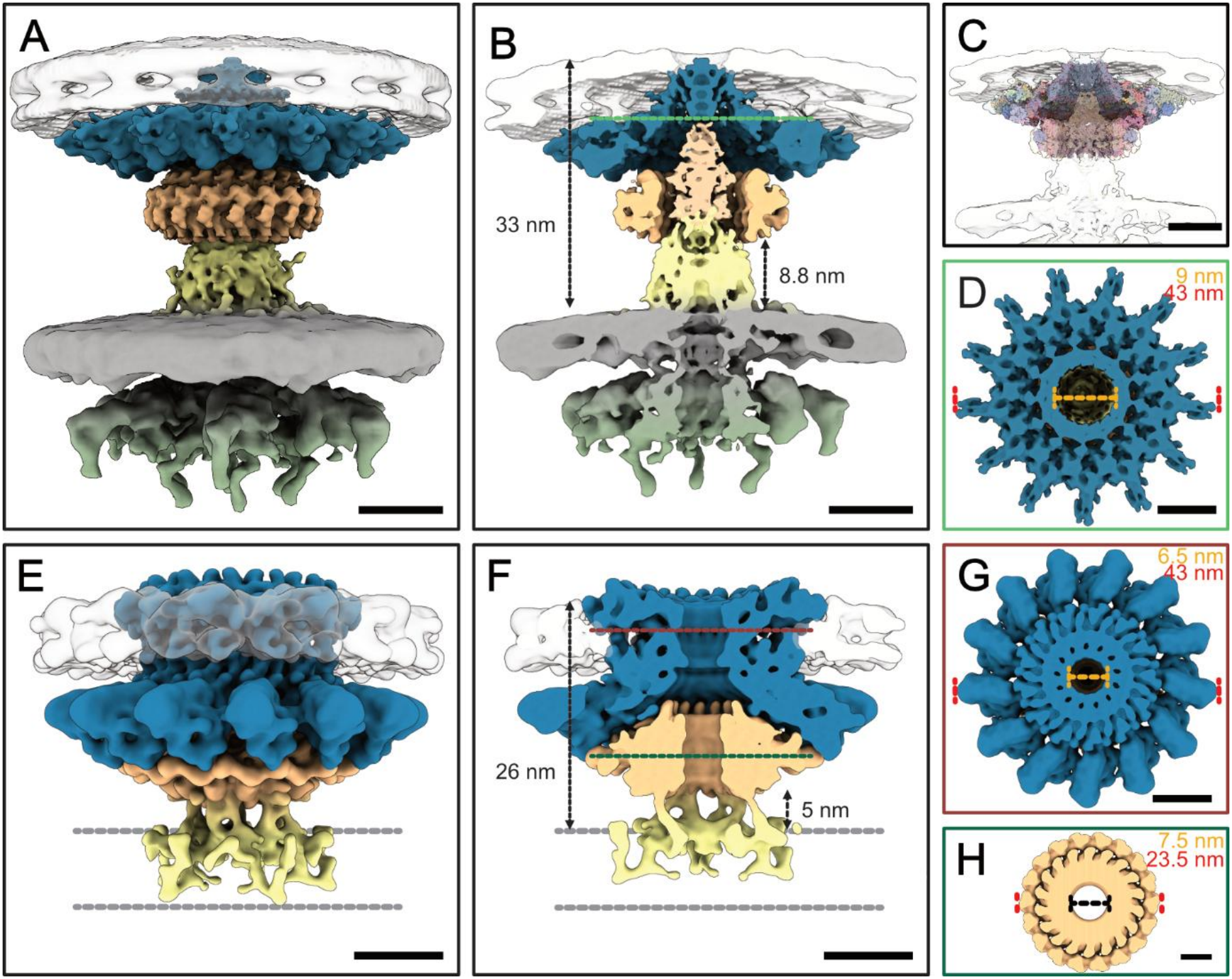
In-situ averages of inactive and active LpT4SS states. **(A)** Composite map of the inactive complex showing bacterial membranes (grey), OMC + dome (blue), PR (orange), plug (salmon), channel (yellow) and ATPase (green). **(B)** Cross-section of A highlighting internal architecture. **(C)** Atomic model (PDB 7MUV) fitted into the OMC–PR density. **(D)** OMC reconstruction with 13 cylindrical densities (red) in the outer leaflet. **(E)** Composite map of the active state, illustrating extensive rearrangements versus A. **(F)** Cross-section of E showing dome remodeling and PR-lumen narrowing. **(G, H)** Cross-sections at positions marked by red and green lines in F. Scale bars: A–G, 10 nm; H, 5 nm

We performed STA of the periplasmic region of Inf-dome-I particles with C13 symmetry, resulting in a 23 Å consensus reconstruction (Supplementary Figure 6). Excluding the dome, OMC components tilted downwards by 10° (Supplementary Figure 6). This downward tilt of the OMC was evident even at the individual-particle level at *Legionella-*macrophage interaction sites (Figure 1F; particle 1). In this average we also observed the arches of the dome tilt backward and extended into the outer membrane (Supplementary Figure 6). In contrast, the channel region in the consensus map was poorly resolved, appearing as a solid piston-like density below the PR with no visible connecting density between the two subassemblies (Supplementary Figure 6).

We next performed symmetry breaking and focused alignment of the aligned Inf-dome-I particles as done for the inactive *Lp*T4SS. Submaps were obtained for the dome (C16, 7 Å), OMC/PR (C13, 16 Å), and PR/Channel (C5, 26 Å); the ATPase complex was not resolved, likely due to conformational heterogeneity (Figure 2E; Supplementary Figure 7).

The composite map of the *Lp*T4SS complex from “Inf-dome-I particles”, hereafter referred to as the “active” *Lp*T4SS, revealed several conformational differences when compared to the closed or inactive state. The axial height of the entire Dot/Icm system contracted from 33 nm to 26 nm, attributable to a ∼3 nm reduction in PR-OMC spacing and shortening of the channel from 9 to 5 nm (Figure 2B vs 2F). The dome vestibule narrowed from 9 nm to 6.5 nm (Figure 2D vs 2G) and the PR outer diameter increased from 21 nm to 23 nm (Figure 2H). Our overall processing workflow for this data set is shown in Supplementary Figure 8. Together, these large conformational changes reveal that the active *Lp*T4SS complex undergoes axial compression coupled with constrictions in the PR and dome lumen, while forming a 4 nm continuous conduit through the outer membrane to extracellular space.

### Changes in the structure and connectivities within the OMC and PR

To investigate the structural changes associated with the different Dot/Icm proteins during the transition from inactive to active states, we first rigid-body docked the atomic models of the OMC and PR (PDB ID: 7MUV) into our inactive-state cryo-ET maps of these subassemblies. Visual inspection showed that map densities matched the locations of large *Lp*T4SS components in the atomic models (Dis3, DotK, DotC), with no major conformational differences observed (Figure 3A-C). Additionally, our *in situ* reconstructions revealed densities flanking the lower third of each DotG C-terminal region; these densities contact DotC and terminate near Dis1 on the OMC rim (Figure 3B; black arrows).

**Figure 3.**
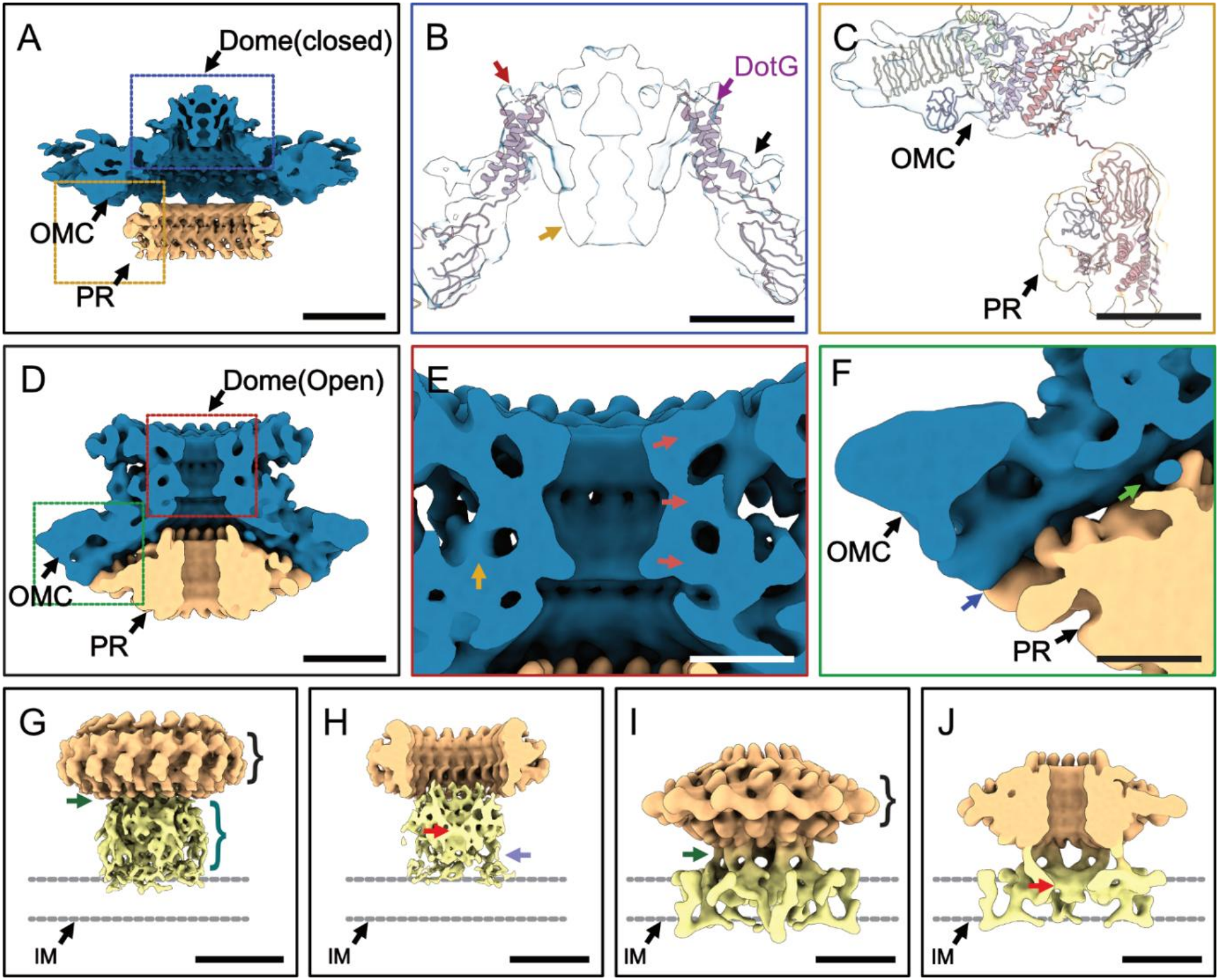
Structural differences between inactive and active LpT4SS states. **(A)** Cross-section of the inactive dome, OMC (blue) and PR (orange). **(B)** Enlarged view of the dome (purple box in A) with PDB 7MUV showing DotG C-termini. Density map (Red arrow), Atomic model of DotG (purple arrow), Unknown density (Orange arrow) **(C)** Enlarged OMC–PR interface (orange box in A) with fitted atomic model. **(D)** Cross-section of the active complex. **(E**) Zoomed dome view (red box in D) highlighting peripheral densities. (Rd and orange arrows) **(F)** Zoomed OMC–PR interface (green box in D) showing active-state tethers. **(G)** Inactive PR (orange) and channel (yellow); green arrow marks their junction. **(H)** Cross-section of G revealing an internal channel constriction (red arrow). **(I)** Active PR-channel composite after axial shortening. **(J)** Cross-section of **I** showing reduced PR lumen and a cytoplasmic-facing pore (red arrow). Scale bars: 5 nm

In the active *Lp*T4SS dome, the arches tilted backward and extended into the outer membrane, forming a continuous 4 nm axial pore open to the extracellular space (Figure 3D). Tilting and extension of the DotG C-terminal arches appeared to be stabilised by three tiers of attachment densities that wrapped the dome at the lower, middle, and upper thirds. These tiers converged onto vertical struts arranged at a larger radius around the dome (Figure 3E, orange arrow), indicating a coordinated remodelling of the dome during activation. These struts occupy the position recently reported for porin III, which was reported to be associated with the dome region of the OMC (*25*). The resolution of the active state obtained in our reconstruction does not allow for unambiguous assignment; however, their position and periodicity are consistent with that assignment. If confirmed, these porins may serve as anchor points for the backward tilting of the dome arches.

Each OMC arm is tilted downward by approximately 10° toward the inner membrane. The tilt was most evident for the Dis3 arms, whose tips were no longer in direct contact with the inner leaflet of the outer membrane (Figure 3D, green box). Notably, this tilt occurred without widening of the OMC; instead, the OMC disk (DotC, DotD, DotK, DotH, Dis1, and Dis2) underwent a clockwise axial twist and rearrangement. The twist is especially evident for DotC: the elongated DotC arms that contact the C-terminal regions of DotG no longer possessed their prominent anticlockwise twist, present in the inactive *Lp*T4SS (Supplementary Figure 9).

At the OMC periphery, an additional density between adjacent arms of Dis3 was detected, hereafter referred to as the bridging-density (Supplementary Figure 9). This density connected adjacent Dis3 arms and contacted the underside of one of the Dis3 arms at the site known to host the OMC copies of DotF. The OMC’s downward tilt also brought its ventral surface into apposition with the PR’s dorsal surface (Figure 3D vs A). The bridging density extended further downward toward the PR where it made two sets of contacts: (i) with the PR itself and (ii) laterally to adjacent bridging densities forming a continuous belt of unassigned density encircling the mid-height of the PR. At this interface, we observed two sets of connections linking the outer and inner rims of the OMC and PR (Figure 3F). The nature of the inner-rim densities remains unresolved due to the application of symmetry and the low occupancy of these densities, but both OMC-PR connections appeared to be associated with the active *Lp*T4SS conformations of these subassemblies.

A second difference in the active *Lp*T4SS reconstruction was the absence of the plug-like density, consistently observed in prior inactive *Lp*T4SS averages (*19–21*, *23*). Concomitantly, the PR lumen narrowed from 10 nm (inactive) to 5 nm (active). In contrast, the PR outer diameter increased from 21 nm (inactive) to 23 nm (active), consistent with the added circumferential belt of density. This finding indicated either dissociation of the plug from the complex or a loss of the ordered plug conformation. Consistent with either interpretation, the narrowed 5 nm PR lumen of the active state *Lp*T4SS reconstruction cannot accommodate the plug in its inactive *Lp*T4SS conformation (Figure 3G vs J).

The channel, as with the rest of the active *Lp*T4SS reconstruction, showed a compression and rotation when in the active state. In the inactive state it appeared as an inverted funnel with a central constriction and a broad, unresolved transmembrane base (Figure 3A). The narrow end of the channel extended 3 nm into the PR lumen, putting it in proximity to the plug (Figure 3G–H). Upon activation, channel height was reduced from 9 nm to 5 nm, contributing to axial contraction of the complex. Channel densities appeared straightened and merged with the distal face of the PR to form a hollow cylinder whose lumen tapered from 6 nm at the PR-facing side to 4 nm on the cytoplasmic-facing side. In this conformation, focused STA of the channel resolved more of the transmembrane-spanning region of the channel when compared to the inactive state, possibly reflecting a more ordered conformation during activation (Figure 3I–J).

### The stalled state reveals a three-tiered ATPase stack beneath the *LpT4SS* channel

The *Lp*T4SS ATPase subcomplex is composed of at least 18 subunits during translocation (12 DotO and 6 DotB) (*21*). In addition, a separate cytoplasmic assembly known as the coupling complex recognises substrates and transfers them to the *Lp*T4SS for secretion. Attempts to resolve the active-state ATPase conformations from wild-type *Legionella* under HAWI conditions were unsuccessful, likely due to conformational and compositional heterogeneity during effector translocation. To reduce the conformational heterogeneity, we stalled translocation by fusing the effector protein RalF to a “poison domain”, either ubiquitin (Ub) or monomeric GFP (mGFP), which stalls the substrate in the translocation channel (*26–28*). Immunoblot analysis of the host cell lysate showed that the previously characterised *Legionella* strains expressing the ubiquitin fusion construct Ub(V76) reduced the presence of cytosolic RalF more effectively than mGFP, indicating more complete translocation stalling. We therefore used the RalF–Ub(V76) for all subsequent cryo-ET analysis (Figure 4A, Supplementary Figure 10) (*29*).

**Figure 4.**
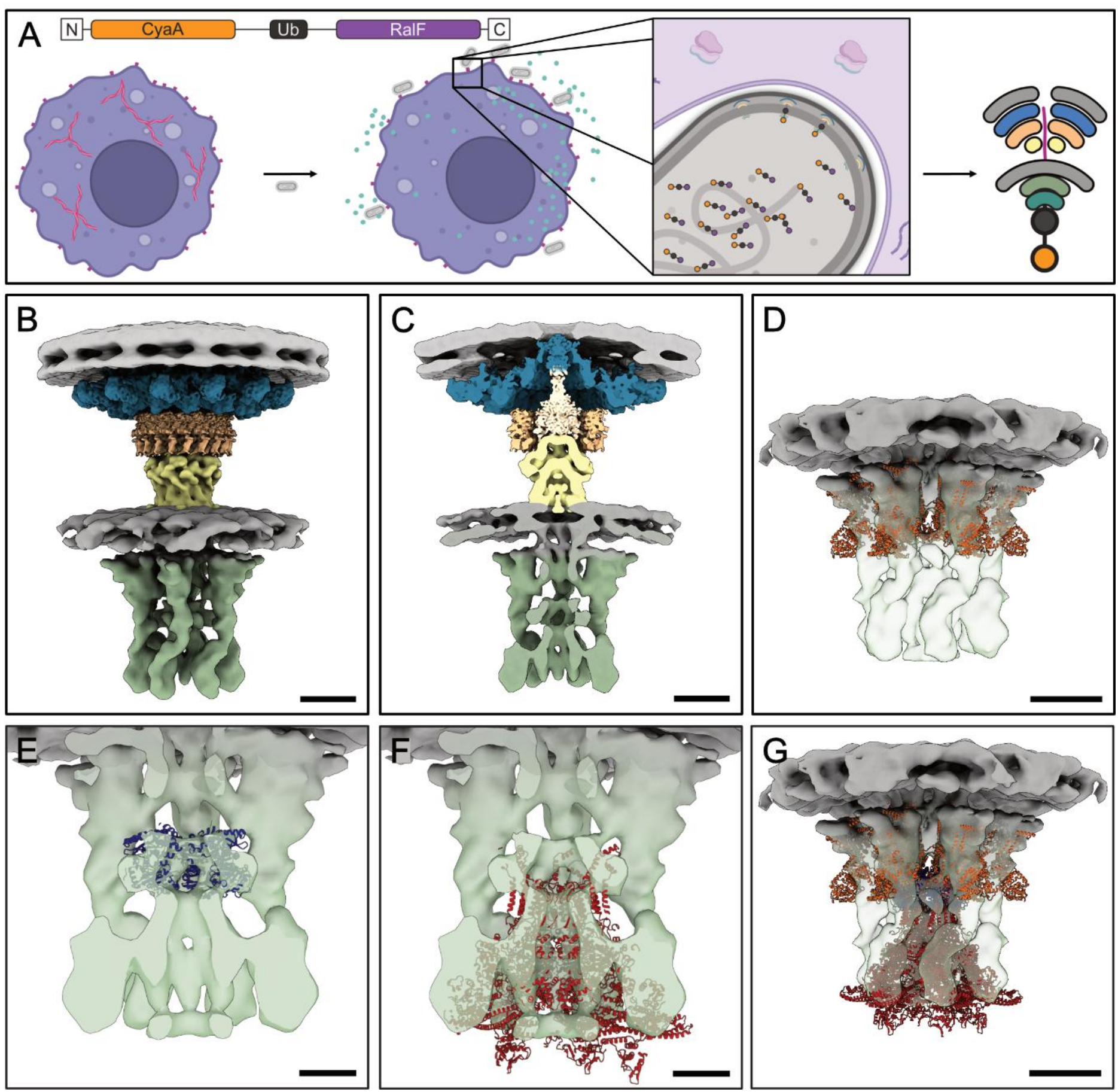
Stalled (jammed) LpT4SS complex exposes a three-tier ATPase stack. **(A)** Workflow schematic for HAWI with poison-domain Legionella strains. **(B)** Composite map of the jammed complex coloured as in Fig. 2A. **(C)** Cross-section of B. **(D)** ATPase density with DotO pseudo-atomic model (Orange) fitted. **(E)** Enlarged view and cross-section with DotB (Blue) (PDB 6GEB) fitted. **(F)** Coupling-complex mode (Red)l fitted into the third ATPase tier. **(G)** Composite rendering of DotO, DotB and the coupling complex within the jammed ATPase density. Scale Bars: 10 nm.

Under HAWI conditions, cryo-ET of these strains yielded 5.8 ± 3.0 complexes per cell pole (n = 130). Subtomogram averaging and classification of 2892 particles from 512 tomograms produced an 11 Å map of the *Lp*T4SS complex (Supplementary Figure 11). Hereafter, the datasets are designated as follow: particles from wild-type *Legionella* strains under HAWI conditions are designated *Lp*T4SS_WT_, those from poison-domain containing strains under HAWI conditions are designated *Lp*T4SS_stalled_ and particles from poison-domain strains without macrophages are *Lp*T4SS_axenic_

In the inner membrane region of the *Lp*T4SS_stalled_ consensus average, below the channel, a 12 nm wide density was present (Supplementary Figure 11). This density below the channel was absent from the *Lp*T4SS_WT_ and *Lp*T4SS_axenic_ consensus averages. Its appearance is consistent with increased ordering of the ATPase/Channel upon stalling.

Focused alignment and classification of the dome region, done similarly as for the *Lp*T4SS_WT_ particles yielded no classes with the open pore, suggesting that poison-domain stalling occurs at a step before dome opening. Furthermore, reconstructions of the periplasmic region using these classes resulted in poor reconstructions. Therefore, an alternative classification method using a cylindrical mask of the periplasmic complex was used. This classification method yielded five stable classes (stall-I: 50%; stall-II: 10%; stall-III: 17%; stall-IV: 9%; stall-V: 14%; Supplementary Figure 11). To define subassembly conformations in class stall-I, we performed symmetry breaking and focused alignment as done for the inactive state. Submaps were obtained for the OMC (C13, 7 Å), PR (C18, 6 Å), PR/channel (C5, 20 Å), which were then used to create a composite map (Figure 4B – C, Supplementary Figure 12).

Focused alignment of the ATPase regions of the five stalled periplasmic classes yielded poor reconstructions. However, focused classification of the ATPase region independent of the periplasmic classification yielded eight classes. The six classes resembled ATPase complexes from inactive state and *Lp*T4SS_axenic_ complexes, consisting of two stacked tiers (Supplementary Figures 5,13). The other two classes, designated stall-ATP-I and stall-ATP-III, showed a third tier not seen in either comparison dataset (Supplementary Figure 14) or in any of the previous studies of the *Lp*T4SS.

The best-resolved class was, stall-ATP-I, which reached an overall resolution of 30 Å. The tier proximal to the inner membrane measured 32 nm in diameter, smaller than in other classes, allowing a rigid-body-fit of a hexamer-of-dimers model of DotO into this region (*19*, *21*) (Figure 4D). Immediately beneath it, a medial tier 11 nm in diameter accommodated the docking of the DotB hexamer, a second ATPase component required for *Lp*T4SS activation (Figure 4E). The distal tier, connected to DotO by slender linkers of unknown identity, matched the reported size and architecture of the *Lp*T4SS coupling complex (*30*, *31*); rigid-body fitting of the pseudoatomic model of the coupling complex consisting of DotL, DotM, DotN, DotY and DotZ into this layer in ChimeraX with a simulated map resolution of 10 Å resulted in a correlation score of 0.91 (Figure 4F). The resulting composite model places DotO, DotB and DotL coaxially stacked beneath the secretion channel (Figure 4G). The full processing pipeline for this dataset is shown in Supplementary Figure 15.

### Steered molecular dynamics simulation reveals structural intermediates leading to activation of the LpT4SS

The active and inactive *in situ* structures of the Dot/Icm system represent distinct conformational states, but the structural states underpinning this transition remain unresolved. To investigate the conformational changes associated with effector passage, we performed steered molecular dynamics (SMD) simulations, pulling the partially unfolded early-stage *L. pneumophila* effector SidI (PDB ID 8JHU) along the central axis through the PR and OMC of a *Lp*T4SS atomic model (PDB ID 7MUV((*32*)) of the *Lp*T4SS (Figure 5A)

**Figure 5.**
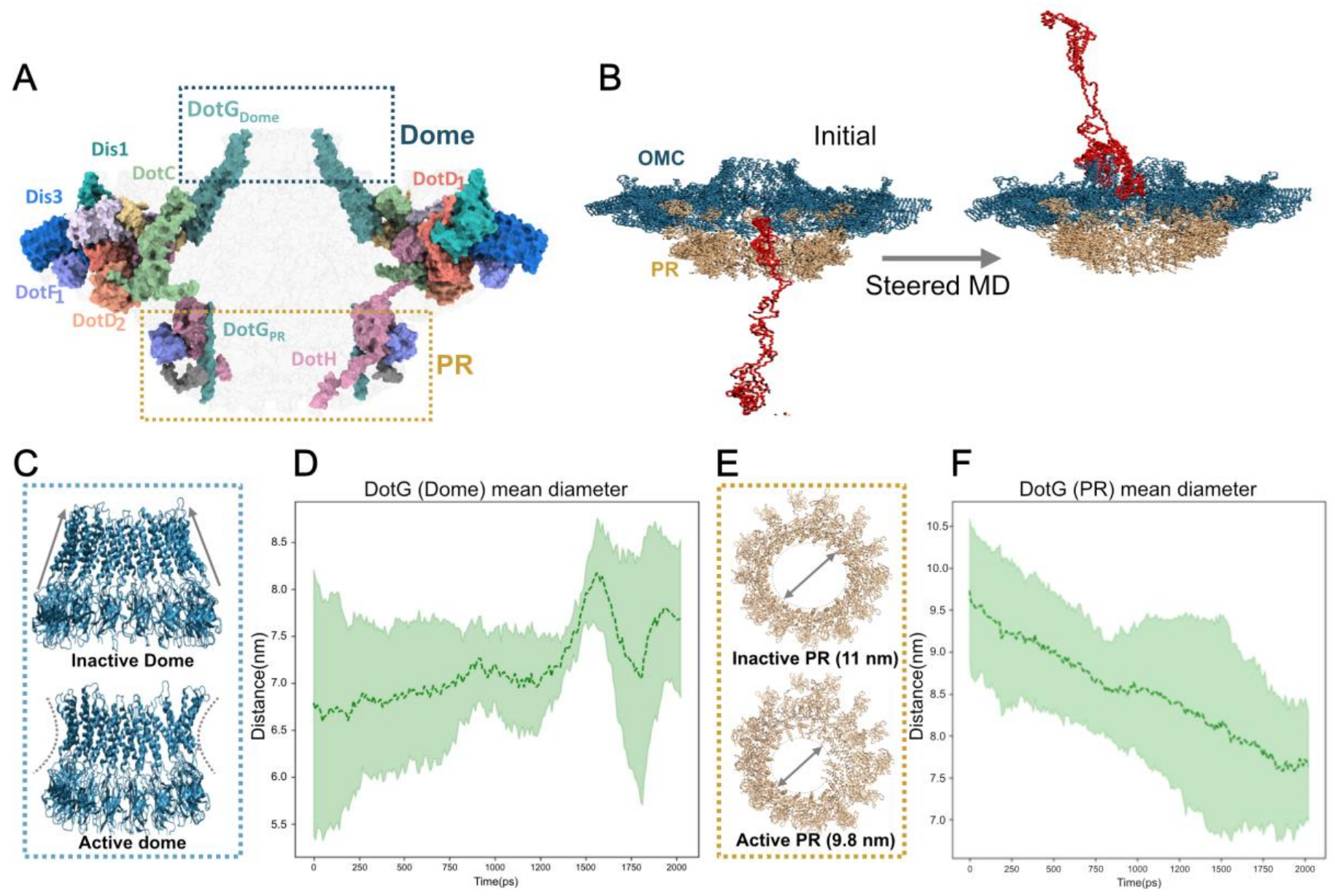
Steered molecular dynamics simulation of the effector protein SidI translocating through the Dot/Icm system. **(A)** Schematic diagram labelling the components of the outer membrane complex and the periplasmic ring. The schematic indicates the DotG (Dome) and DotG (PR) regions measured during the steered simulation. **(B)** Left: The initial state of the simulation, depicting the outer membrane complex (OMC; blue), periplasmic ring (PR; orange) and the partially unfolded effector protein SidI (red). Right: Representative frame of the simulation illustrating the partial translocation of SidI through the Dot/Icm system. **(C)** The inactive state conformation of the antenna projections of DotG in the dome region of the OMC. Grey arrows indicate the overall direction and conical shape of the dome in its inactive state. During translocation, the antenna projections of DotG (Dome) tilt backward to create a wider central opening, as shown. The conformational change is illustrated by the dashed grey lines. **(D)** The plot shows that the backward tilting of the individual antenna projections was accompanied by an increase in the average inter-subunit diameter of approximately 2 nm, facilitating formation of a wider conduit. **(E)** The PR, the diameter of the lumen contracted from 11 nm to 9.8 nm, **(F)** The mean inter-subunit diameter decreasing from approximately 9.7 nm to 7.7 nm this reduction may facilitate the decreased lumen diameter observed in (E). This observation is consistent with reconstructions of active secretion systems obtained by STA.

**Figure 6.**
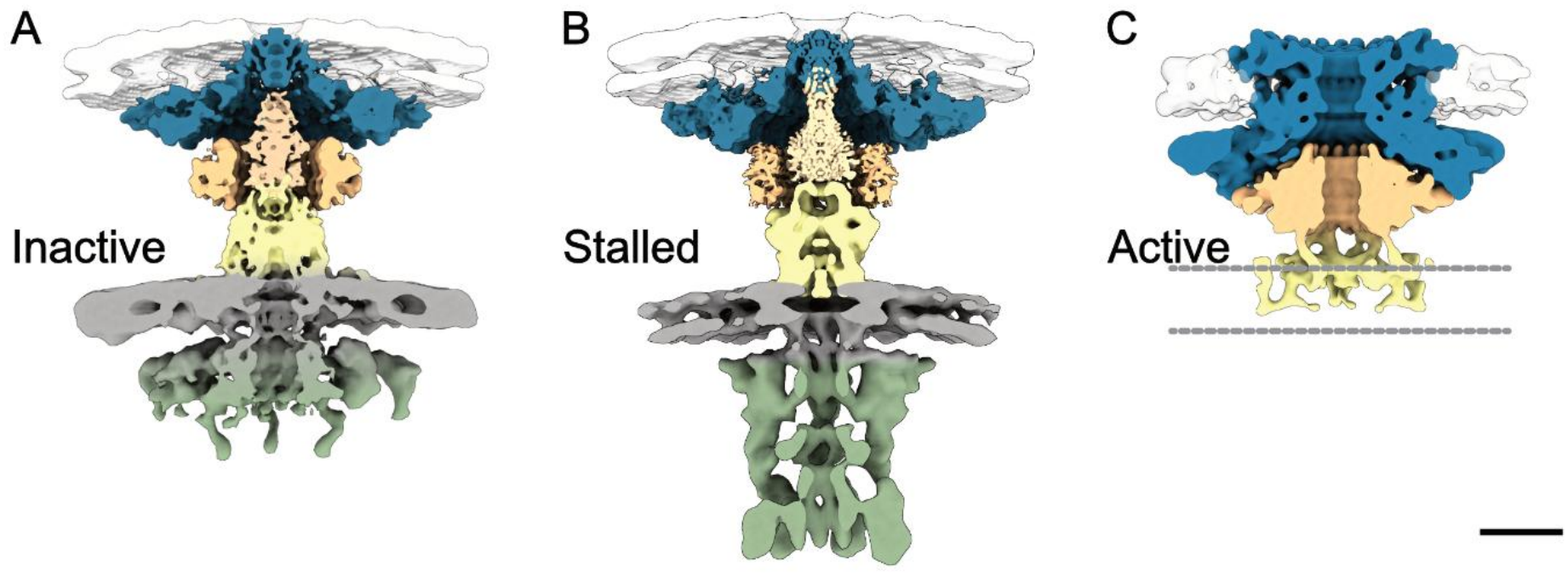
Composite structures of the inactive, jammed and active Dot/Icm secretion system determined using subtomogram averaging (STA) enabled by HAWI. (A) Composite structure of the inactive Dot/Icm system. (B) composite structure of the poison domain stalled Dot/Icm system in Lp02 Legionella strains, showing the altered ATPase complex. (C) Composite structure of the active state of the Dot/Icm system determined using the HAWI approach. Sub-complexes are coloured as follows: Outer membrane complex (OMC; blue), Periplasmic ring (PR; orange), plug (salmon), channel (yellow) and ATPase complex (green). Scale Bars: 10 nm

During simulated translocation, the complex underwent axial compression, with reduced spacing between the ventral surface of the OMC disc and the dorsal surface of the PR (Figure 5B). In the dome, the antenna-like projections formed by the C-termini of DotG underwent a hinge-like motion, tilting backwards and upwards to widen the translocation conduit increasing the inter-subunit distance by 2 nm (Figure 5C). To further quantify regional conformational changes, we measured the mean distance between opposing subunits across the dome, OMC disc and PR. Within the OMC disc we observed only minor mean distance changes, DotC exhibited the largest conformational response. Its subunits underwent coordinated rearrangements as partially unfolded SidI approached the dome–disc interface, reducing their mean inter-subunit distance by 0.5 nm (Supplementary Figure 17). While the corresponding distance between Dis2 subunits increased by 0.3 nm (Supplementary Figure 17), consistent with relatively modest changes in the overall diameter of the OMC disc. The PR lumen narrowed during effector passage, potentially contributing to the movement of SidI towards the OMC and dome. This constriction was accompanied by reductions in the mean inter-subunit distances of DotG, from 9.7 to 8.2 nm, and DotH, from 9.8 to 8.2 nm. Following SidI passage through the PR, these distances partially recovered towards their initial values (Supplementary Figure.18A-D).

Together, the SMD simulations recapitulated key structural differences between the inactive and active states resolved by STA (Figures. 2, 3 and 6): an upward and backward tilting of the dome projections to open the translocation conduit, the OMC diameter remained largely unchanged, an axial compression of the complex, and a lateral constriction of the PR lumen. These results suggest that effector translocation is accompanied by coordinated conformational rearrangements across the *Lp*T4SS apparatus.

## Discussion

One of the defining features of the *Lp*T4SS is its stringent regulation of effector release, ensuring rapid and efficient export upon host-cell contact. This precise control is essential for Legionella to manipulate host defences in a spatiotemporally coordinated manner and establish a replicative niche within host cells. However, the structural basis underlying this effector translocation process through the *Lp*T4SS remains unresolved (*22*).

In both type IVA and type IVB secretion systems, the C-terminal domains of VirB10 homologues form dome-like structures in the outer membrane that have been implicated as the final gate controlling the substrate release into the extracellular space (*33*). Recent *in situ* structural studies have further shown that DotA–IcmX assembles into a pentameric protochannel encircled by outer membrane porins, which remodels into an extended trans-envelope conduit upon treatment with host-cell lysates (*19*). However, the mechanisms by which the outer membrane, periplasmic, and cytoplasmic sub-complexes are coordinated during effector translocation remain unknown. Here, using our HAWI infection model, which simulates native *Legionella*-host interaction and effector translocation, together with engineered effector proteins, we resolved the first open and substrate-stalled structures of the *Lp*T4SS *in situ* in bacteria directly interacting with intact murine macrophages. Our *in situ* structures reveal that activation of the *Lp*T4SS is accompanied by axial twisting of the outer membrane complex (OMC), opening of its dome-like structure, and remodelling of the central channel. Together, these conformational changes constitute a mechanically coupled gating transition that establishes a continuous trans-envelope conduit for effector translocation.

The adoption of a perpendicular “open” conformation by the dome arms is coupled to a coordinated rearrangement of the OMC and its engagement with the periplasmic ring (PR). Under HAWI conditions, the arches of the dome tilt backwards and upwards to create a 4 nm wide outer membrane pore, the OMC twists clockwise with a ∼10° downward tilt, and new bridging contacts couple the OMC to the PR. Rather than a series of discrete conformational transitions, we interpret the observed rotation, counter-rotation and tilting of the OMC, coupling of the OMC to the PR, and central-channel opening as a single, concerted activation event. Consistent with this interpretation, the plug density, present in all inactive state reconstructions, appears to be displaced or absent from the active-state structure, the PR lumen is constricted, and the overall height of the complex is shortened. The channel shortens and straightens into a cylinder with a tapered lumen, continuous with the now empty PR, forming a continuous conduit to the extracellular space. Together, these structural rearrangements establish an unobstructed conduit for effectors to pass from the cytoplasm to the extracellular space. We note, however, that the absence of plug density does not establish its complete dissociation from the complex; the plug may have undergone conformational rearrangement, been repositioned, or been ejected from the complex entirely. Our findings suggest that there may be an initial contact-induced compression of the *Lp*T4SS and gate opening, with the surrounding Porin III ring (*8*, *10*) potentially serving as an outer membrane scaffold and fulcrum that facilitates backward-tilting DotG arches (Figure 3D, E). The reinforced Porin III-DotG assembly may help to stabilise the 4 nm pore during the translocation of its diverse array of effector proteins. Tight membrane apposition and internal channel streamlining may act in concert to directly translocate effector proteins across the host–pathogen interface.

Previous *in situ* and *in silico* T4ASS structural studies proposed that the antenna projections of VirB10 tilt backwards to permit conduit formation (*15*, *34*, *35*). In our active state reconstruction, we capture an analogous movement of the DotG antenna projections. Given the close structural similarities between the antennae of DotG and VirB10 (*4*), we propose these systems may operate under a similar conserved mechanism. Additionally, our active-state structure reveals coordinated remodelling of the OMC and PR, their coupling to the central channel, and an overall axial shortening of the complex. Notably, axial shortening for the complex has previously been reported upon binding of DotB to DotO (*21*), suggesting that conformational rearrangements across the periplasmic subcomplexes are tightly coordinated with the conformational state of the cytoplasmic complex and could provide a structural basis for long-range communication across the secretion apparatus.

The convergence of torsional rearrangement, constriction, and inter-subcomplex coupling in the active state strongly supports a previously proposed model in which symmetry-enabled ratcheting drives *Lp*T4SS activation (*4*). Such a ratcheting mechanism could provide a rationale for the extensive symmetry mismatches within the *Lp*T4SS system, as symmetry mismatches can be used to increase structural flexibility and facilitate energy transfer across molecular interfaces (*36*, *37*). In this context, narrowing of the PR lumen to ∼5 nm, closely matching the diameter of the straightened channel and outer membrane pore, likely acts as an aperture-like seal and mechanical guide that centres substrates being translocated, prevents periplasmic leakage or backsliding, and couples lateral contraction to axial movement. Although substrate density was not directly observed in our active-state averages, the reversible PR constriction observed during simulated SidI passage (Figure 5 and Supplementary Figure 18) further suggests that dynamic PR constriction could operate in concert with the cytoplasmic ATPases to promote directional, peristaltic-like transport. We therefore propose that energy derived from the ATPases may be converted into defined mechanical motions through these structurally mismatched yet mechanically coupled interfaces, potentially driving the directional transport of substrates across the bacterial envelope.

To further elucidate the mechanism of substrate translocation through the *Lp*T4SS system, we employed a poison domain-containing effector to stall the *Lp*T4SS complex during secretion. Structural analyses of the stalled *Lp*T4SS revealed a reduced heterogeneity and allowed the visualisation of the ATPase complex in an activated *Lp*T4SS system. Using this system, we identified a subset of particles that resolved into a three-tiered, coaxial assembly. Due to higher stability and greater resolution of these reconstructions, we were able to dock an atomic model of the DotB hexamer into the medial tier of stall-ATP-I. The assignment of this density as DotB is supported by the concurrent structural alterations in DotO and the inner membrane that are attributed to DotB binding: a pronounced 20° twist in the DotO complex, widening of the central DotO channel from 4 to ∼7 nm, and the formation of a tapered inner membrane pore directly above the DotO channel (*21*, *38*). Notably, the latter two features are absent in axenic datasets processed in parallel, suggesting that stalling the complex captures an otherwise transient intermediate rather than a reconstruction artefact.

At the distal end of both stall-ATP-I and stall-ATP-III, we observed a dome-shaped density with six arm-like extensions, with clearer definition of the arms in stall-ATP-III. The architecture of this density resembles the proposed models of the *Lp*T4SS coupling complex (*31*) and accommodates a pseudo-atomic model of the coupling complex consisting of DotL, DotM, DotN, DotY and, DotZ docked into the distal densities of both classes.

In our proposed model, which extends recent structural analyses of the periplasmic DotA– IcmX conduit (*19*) to the cytoplasmic motor machinery, the three ATPases of the *Lp*T4SS system assemble into a coaxial stack, comprising DotO (proximal to the membrane; hexamer-of-dimers) capped by DotB (medial; hexamer) and the coupling complex (hexamer; distal to the membrane). This organisation echoes the layered ATPase logic described for the Cag T4SS (*39*). Given that the Cagα/Cagβ/CagE serve similar structural and functional roles as DotO/DotB/DotL (*40–42*), this arrangement suggests a broadly conserved solution for coupling energy input across evolutionarily divergent T4SSs. An intriguing structural feature of these stalled classes is the reciprocal decrease in resolution of tiers. In the stall-ATP-III, the distal (coupling-complex) density appears to be better resolved while the medial (DotB) tier appears conformationally altered and lower resolution, while in class stall-ATP-I, the medial (DotB) tier appears to be in a similar pillar-like density of unassigned identity to the docked atomic model while the distal density is less well resolved compared to class III. Taken together, these classes may represent closely related intermediate states and/or differential stabilisation of different tiers during effector translocation.

Combined, our active state periplasmic complex with the stalled state ATPase reconstructions suggest that activation of the *Lp*T4SS involves a “compress and twist” transition: The twisting of OMC components, coupled to backward tilting of the DotG arches, constriction of the PR lumen and shortening of the entire complex. Together, these conformational changes result in a continuous conduit for the translocation of effector proteins.

Recent reports suggest that direct contact between the outermost DotG loops and target-membrane lipids may be sufficient to prime the T4SS independently of ATP hydrolysis, inducing lipid mixing prior to substrate transfer (*43*). Combined with our observation that poison-domain stalling stabilises the three-tiered cytoplasmic ATPase stack and inner-membrane pore while the outer membrane dome remains closed, these results raise the possibility of a dual-checkpoint gating mechanism: lipid engagement by DotG might prime the outer membrane complex from the outside in, whereas substrate loading and ATPase assembly could couple inner-membrane pore opening from the inside out. The exact spatio-temporal sequence of these events, and the signals that energetically synchronise the cytoplasmic and periplasmic transitions, remain unresolved and will require further investigation.

## Data Availability

Subtomogram averages of the inactive and active Dot/Icm periplasmic complexes (EMDB accession numbers EMDXXX and XXX) and the inactive and stalled ATPase complexes (EMDB accession numbers EMDXXX and XXX) have been deposited in the Electron Microscopy Data Bank (EMDB)

## Acknowledgements

Cryo-ET data processing was supported by The University of Melbourne’s Research Computing Services. We also acknowledge the Ian Holmes Imaging Centre for access to microscopy facilities. We would like to thank the Scipion team for their help with metadata software compatibility, and A/Prof. Joseph Vogel (Washington University School of Medicine in St. Louis), Prof. Elizabeth Hartland (Hudson Institute of Medical Research) and Prof. Ralph Isberg (Tufts University School of Medicine) for providing the Legionella pneumophila strains used in this study.

## Authors contributions

Conceptualisation, D.G., D.S; study design, D.G., D.S.; methodology, D.S., M.M., M.J., A.N., T.K., J.M., D.G; formal analysis, D.S., M.M., M.J., A.N., T.K., J.M., D.G; investigation, D.S., M.M., M.J., A.N., T.K., J.M., D.G; data curation, D.S., D.G., writing – original draft, D.S., and D.G.; writing – review & editing, all authors; funding acquisition, D.S., M.M., M.J., A.N., T.K., J.M., D.G.

## Materials and Methods

### Cell and Bacterial Culture

Murine immortalised bone marrow-derived macrophages (IBMDMs) (a gift from Hudson laboratory, Monash University) were recovered from frozen stocks and cultured in RPMI 1640 medium (Glibco) supplemented with 10% (v/v) FBS (Cell Sera) hereafter referred to as RPMI/FBS10 at 37°C and 5% CO₂. Cells were passaged every 2 days to maintain ∼50% confluency. A minimum of three passages were performed prior to infection assays. *Legionella* strains were grown on ACES [N-(2-acetamido)-2-aminoethanesulfonic acid]-buffered charcoal yeast extract (CYE) agar plates or in ACES-buffered yeast extract (AYE) broth supplemented with thymidine (100 μg ml^−1^) (AYET or CYET). Where appropriate, cultures contained 100 μg ml^−1^ streptomycin or 10 μg ml^−1^ chloramphenicol.

### Cell Treatment and infection with *L. pneumophila* (Confocal Microscopy)

IBMDMs were scraped, checked for viability and seeded into µ-slide 8-well chamber slides (iBiDi) at 3 x 10^4^ cells/well. Cells were further incubated for 24 Hrs at 37°C in 5% CO_2_ to allow for attachment and growth. Prior to infection, cells were incubated in RPMI/FBS10 containing 15 µM cytochalasin D (abcam) for 1 hour then washed twice with PBS and RPMI/FBS10. IBMDM membranes were stained with CellMask™ Green Plasma Membrane Stain (Thermo Fisher Scientific Australia Pty Ltd) according to manufacturer instructions. Simultaneously, *Legionella* strains were incubated with anti-*Legionella* LPS antibodies (Thermo Fisher Scientific Australia Pty Ltd) (1∶200 dilution) for 30 minutes, after which the bacterial membranes were stained with CellMask™ Deep Red Membrane Stain (Thermo Fisher Scientific Australia Pty Ltd) according to manufacture instructions. Each well was then infected with bacteria at a multiplicity of infection (MOI) of 50 (assuming OD= 1 is a ∼1.4 × 10^9^ CFU/mL). The IBMDMs and *Legionella* were incubated at 37°C in a 5% CO2 incubator for one hour to allow for bacterium – cell contact. Cells and bacteria were then imaged using a Zeiss LSM880 confocal laser scanner microscope, and images were processed using Zen (Zeiss) and Fiji (ImageJ) software.

### Cell Treatment and infection with *L. pneumophila* (Cryo-ET)

Gold Quantifoil R2/2 holey carbon grids (Quantifoil Micro Tools GmbH, Jena, Germany) were placed into a 35mm µ-Dish (iBiDi) and incubated in 1 mL of RPMI/FBS10 for at least 4 hours. IBMDMs were then seeded into each µ-Dish containing the grids at density of 1 x 10^5^ cells per dish. The treatment and infection steps were identical to those described for confocal microscopy, except that membrane staining was omitted.

### Immunoblot translocation assays

Translocation of CyaA-fused RalF constructs, with or without the poison domain, was assessed during infection as previously reported (*44*). Briefly, host cell lysates were prepared 1 h post-infection by incubation in PBS with 0.2% saponin (w/v). Total protein from the infected cells was precipitated using methanol/chloroform (*45*). Samples were analysed by SDS-PAGE and western blotting with anti-CyaA and anti-GAPDH antibodies. To detect HA-fused RalF secreted into the extracellular medium, cytochalasin D-treated macrophages were infected with opsonized *Legionella* strains as described above for confocal microscopy experiments. Culture medium was removed 1 h post-infection and centrifuged at 5000 ×*g* for 20 minutes at 4 °C to remove bacterial cells. Total protein from the cell free supernatant was concentrated by trichloroacetic acid precipitation and analysed by SDS-PAGE and western blotting with anti-HA-antibody previously reported (*46*). The *Legionella* Lp03 (Δ*dotA*) strain served as negative controls for extracellular secretion assays.

### Cryo-ET sample vitrification and data collection

Prior to vitrification 4 µL of 10 nm colloidal gold beads pre-coated with BSA (Sigma-Aldrich, Australia) was pipetted onto each grid. Grids were back blotted for 10 – 12 s (under 100% humidity conditions and 37°C) and plunge frozen in liquid ethane using a Vitrobot Mark IV, FEI (ThermoFisher Scientific). Tilt series of IBMDM/Lp02 and IBMDM/Lp02-Ub(V76)-RalF interactions were collected on an FEI Titan Krios G4, operating at 300 keV (Thermo Fisher Scientific), equipped with a BioQuantum K3 Imaging Filter (slit width 20 eV), a K3 direct electron detector (Gatan) and Tomography 5.10 software.

For the IBMDM/Lp02 dataset, tilt series were acquired from −60° to +60° in 2° increments, with a defocus of −8 μm and a total electron fluence of 120 e^−^/Å^2^ at a nominal pixel size of 3.39 Å/pix. For the IBMDM/Lp02-Ub(V76)-RalF dataset, tilt series were collected from −51° to +51° in 3° increments with a defocus of −4 μm, a total electron fluence of 120 e^−^/Å^2^ and a nominal pixel size of 1.60 Å/pix.

### Tomogram reconstruction and subtomogram averaging

All data processing was performed under the Scipion framework (*47*, *48*) unless otherwise noted. Motion correction was done using MotionCor2/3 (*49*) and individual tilt images were assembled into full tilt series. CTF parameters for each tilt series was estimated using AreTomo2 (*50*). Tilt series were visually inspected, and poor-quality tilt images or those with poor quality CTF fits were removed before further processing.

Curated tilt series were manually aligned using IMOD (*51*), then binned x4 (13.56 Å/pix) or x8 (12.824 Å/pix) and CTF corrected prior to tomogram reconstruction. Tomograms were reconstructed using either Simultaneous Iterative Reconstruction Technique (SIRT) or Weighted Back Projection (WBP) using Tomo3d (*52*). SIRT reconstructions were used for visualisation and particle picking while WBP reconstructions were used for initial subtomogram averaging. Some exemplary tilt series were denoised using the standalone programs DeepDeWedge (*53*) or CryoLithe for visualisation (*54*).

Particles were picked manually using EMAN2 (*55*). For the IBMDM/Lp02 dataset 1914 particles were obtained from 400 tomograms, and for the IBMDM/Lp02-Ub(V76)-RalF dataset, 2892 particles were obtained from 479 tomograms. Subtomograms were extracted with Dynamo (*56*) with box sizes of either 90 (13.56 Å/pix) or 52 (12.824 Å/pix). Initial subtomogram averaging (STA) was performed using Dynamo for 12 alignment iterations with C1 and C13 symmetry. The resulting alignments were used to extract pre-centred particles x2 (6.78 Å/pix) or x4 (6.41 Å/pix) using a standalone version of EMAN2; low-resolution averages from Dynamo served as initial models for EMAN2 alignment. The subtomograms were contrast transfer function (CTF) corrected at the per-particle-per-tilt level during extraction using EMAN2. The subtomograms were then aligned and averaged, to obtain initial alignments, which were then used to re-extract particles from each tilt series without binning with box sizes of 256 (3.39 Å/pix) and 360/416 (1.60 Å/pix) for each dataset. These particles we then used for homogeneous refinement with C13 symmetry. To further resolve the Dome, OMC, PR, Channel and ATPase regions, focused alignment with symmetry breaking to previously published symmetries for each region was performed. From this initial symmetry breaking runs each subcomplex was subjected to multiple rounds of 3D classification and refinement.

### Simulation Methods

The structure of the Type IV secretin system was taken from the PDB ID 7MUV (*12*) and has been used as the initial structure, after modelling the missing residues in Uni-Fold (*57*), with a C18 symmetry imposed on DotH modelling. The model consists of the Dome region, the Outer Membrane Complex and the Periplasmic Region. Two sets of simulations have been performed; with the effector protein SidI; the structure of which has been taken from the PDB ID 8JHU (*58*). The toxin was placed at the entrance of the channel i.e., just at the periplasmic region in two configurations. One folded, and the other in an unfolded state. To obtain the unfolded state, three sets of simulations have been performed with temperatures ranging from 300K to 600K on the PDB 8JHU, which originally was in a folded state. The Fraction of Native Contacts were calculated for all the simulations, and finally a state from the 600K simulation was taken, having a fraction of native contact 0.65 (Supplementary Figure 19). In another set of simulations, the IcmX pentamer was also modelled and was pulled through the secretin channel. The Icmx simulation is named as the T4SS-plug density simulations, the folded SidI simulation is called T4SS-fSidI and the unfolded one is referred to as T4SS-uSidI.

All the systems (including the high temperature SidI simulations), were parameterised in CHARMM36 force field (*59*), with CHARMM TIP3P water as solvent molecules (*60*). The number of atoms in the T4SS modelled complex was 387438, The SidI has 18979 atoms and the IcmX pentamer has 33295 atoms. The reported particle numbers for each system accounts for the protein atoms, solvent atoms and the ions used for neutralisation of the system. The T4SS-fSidI system has 6936900 particles, out of which 6529950 were solvent atoms, and 533 were CL atoms. NVT equilibrations were done in two steps, first with position restraint and then without restraints at 303.15 K using Nose-Hoover thermostat (*61*, *62*).

A Steered Molecular Dynamics Simulation(SMD) was performed using a non-equilibrium pulling module implemented in Gromacs (*63*), with a pulling rate of 0.002 nm/ps; and pulling rate constant of 1000 kJ/mol/nm2. The simulation was carried out for 16ns; with a 2fs time step. The T4SS-uSidI has 12626674 particles, with 12219726 solvent atoms and 532 Cl atoms. The equilibration was performed in the above-mentioned manner, and a non-equilibrium pulling was done using for 5.1 ns, using a pulling rate of 0.01 nm/ps; and with a rate constant of 1000 kJ/mol/nm^2^. Similarly, the T4SS-plugdensity system had 7523804 particles, including 2367508 molecules and 547 Cl atoms. The SMD was done for 8.4 ns, with a rate of 0.01 ps/nm and rate constant of 5000 kJ/mol/nm^2^. The visualisation and production of the movies were done using VMD (*64*).

## Supplementary Figures

**Supplementary Figure 1.**
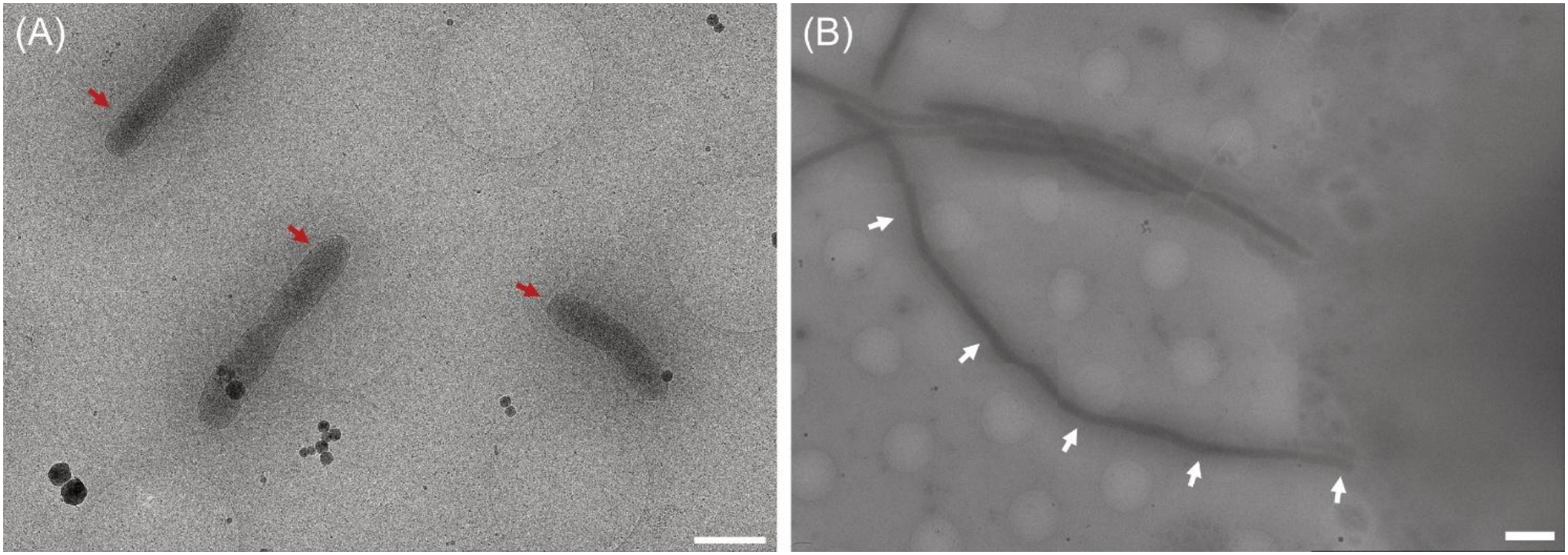
Comparison of *Legionella pneumophilia* morphology under axenic and infection conditions. **(A)** Cryo-TEM of the stationary phase form of *L. pneumophilia* (red arrows) observed in axenic cultures, each measuring less than 2.5 µm in length. **(B)** Cryo-TEM image of the HWAI system, showing an *L. pneumophilia* cell (white arrows) exhibiting filamentous morphology, approximately 26 µm in length, in close contact with a macrophage. Scale bars (A) - 1 µm and (B) - 2 µm.

**Supplementary Figure 2.**
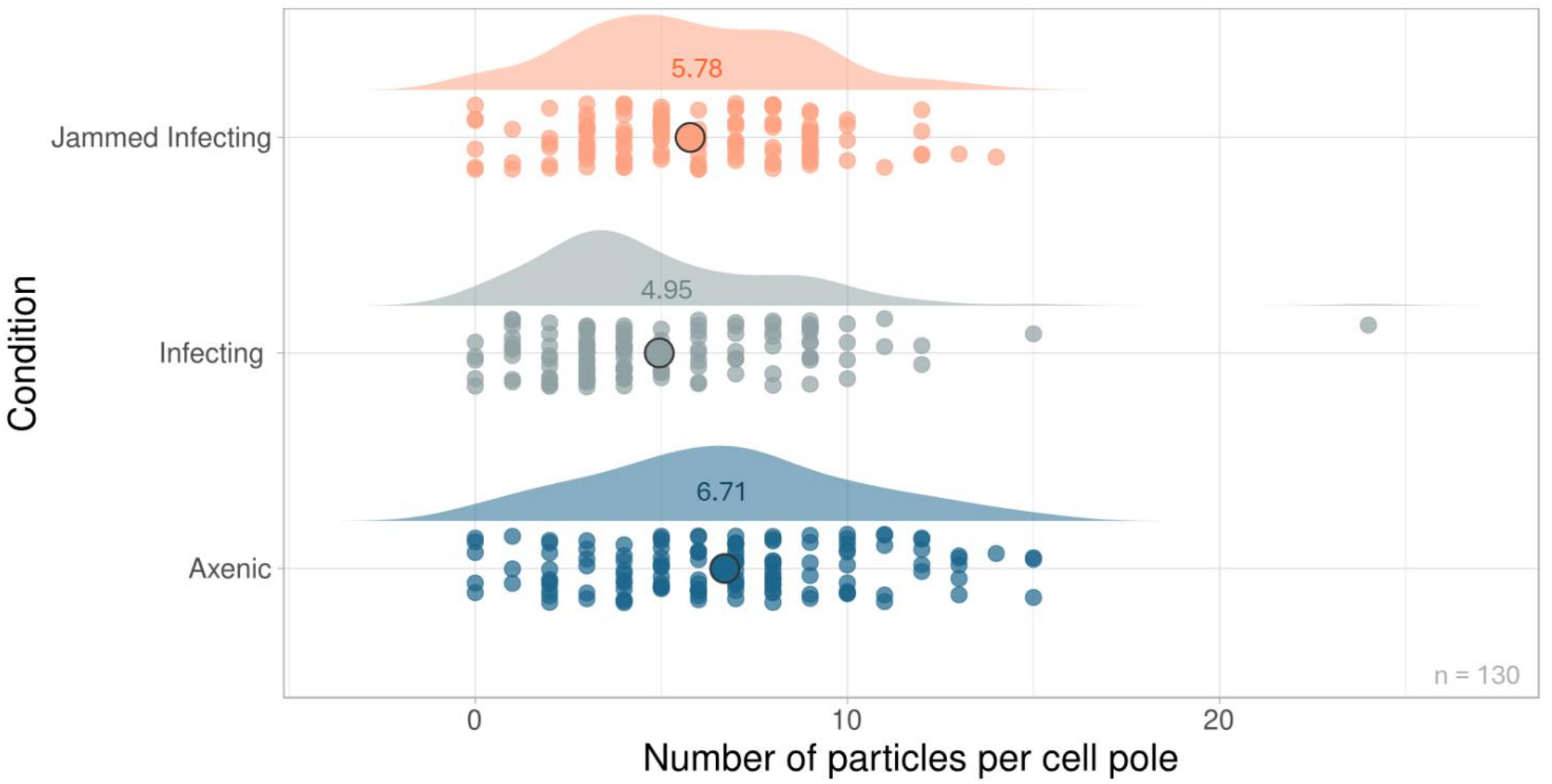
Quantification of Dot/Icm Secretion systems per cell pole under different interaction conditions. The Plot shows the mean and frequency distribution of T4SS counts per condition.

**Supplementary Figure 3.**
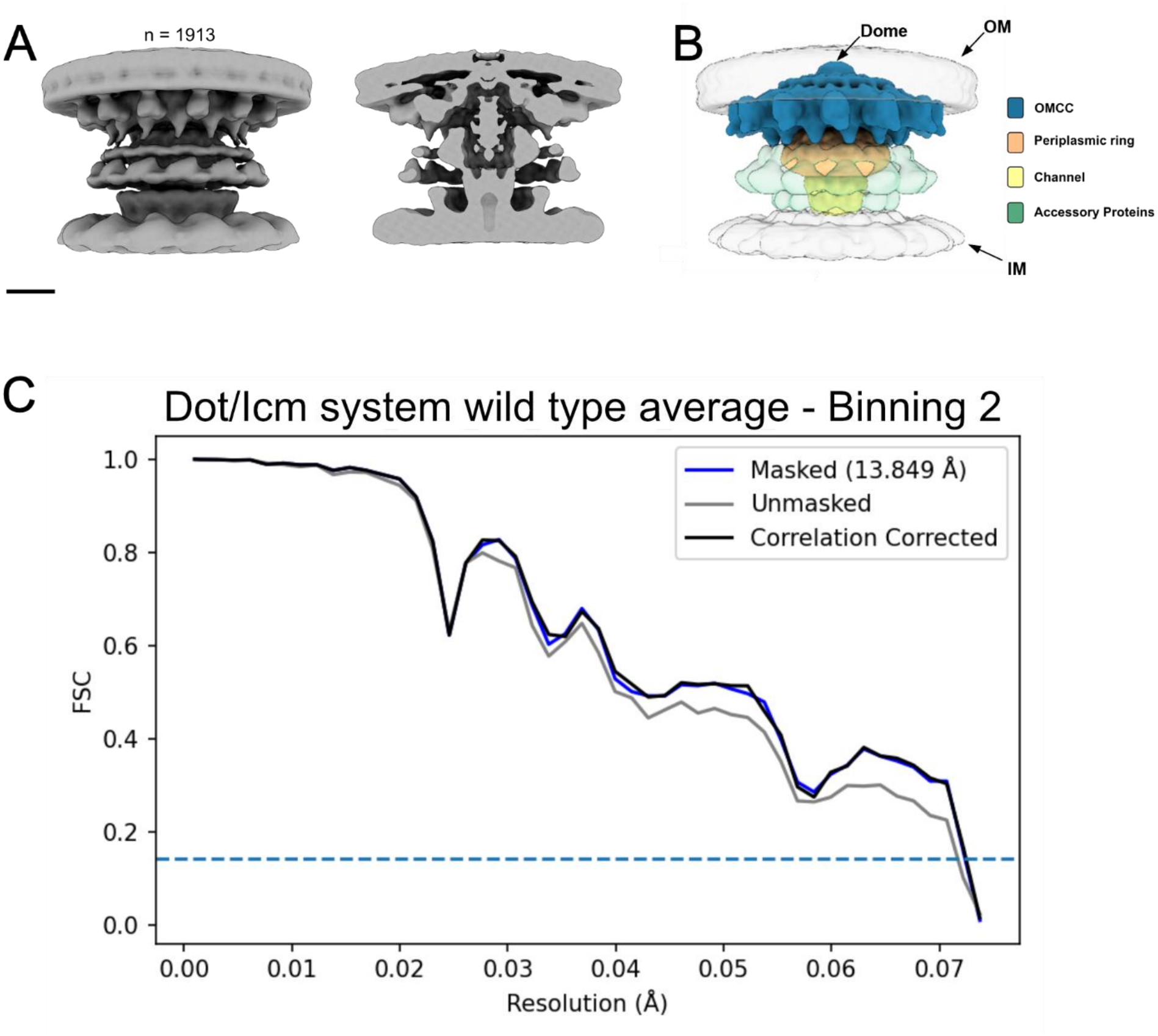
Subtomogram average of the *LpT4SS* from all picked particles of the wild-type dataset. (A) Shows the subtomogram average and its cross section. (B) Shows the segmented average colored to highlight the different subcomplexes present in the system. (C) Fourier shell correlation curve of the sub tomogram average. Scale bar – 10 nm

**Supplementary Figure 4.**
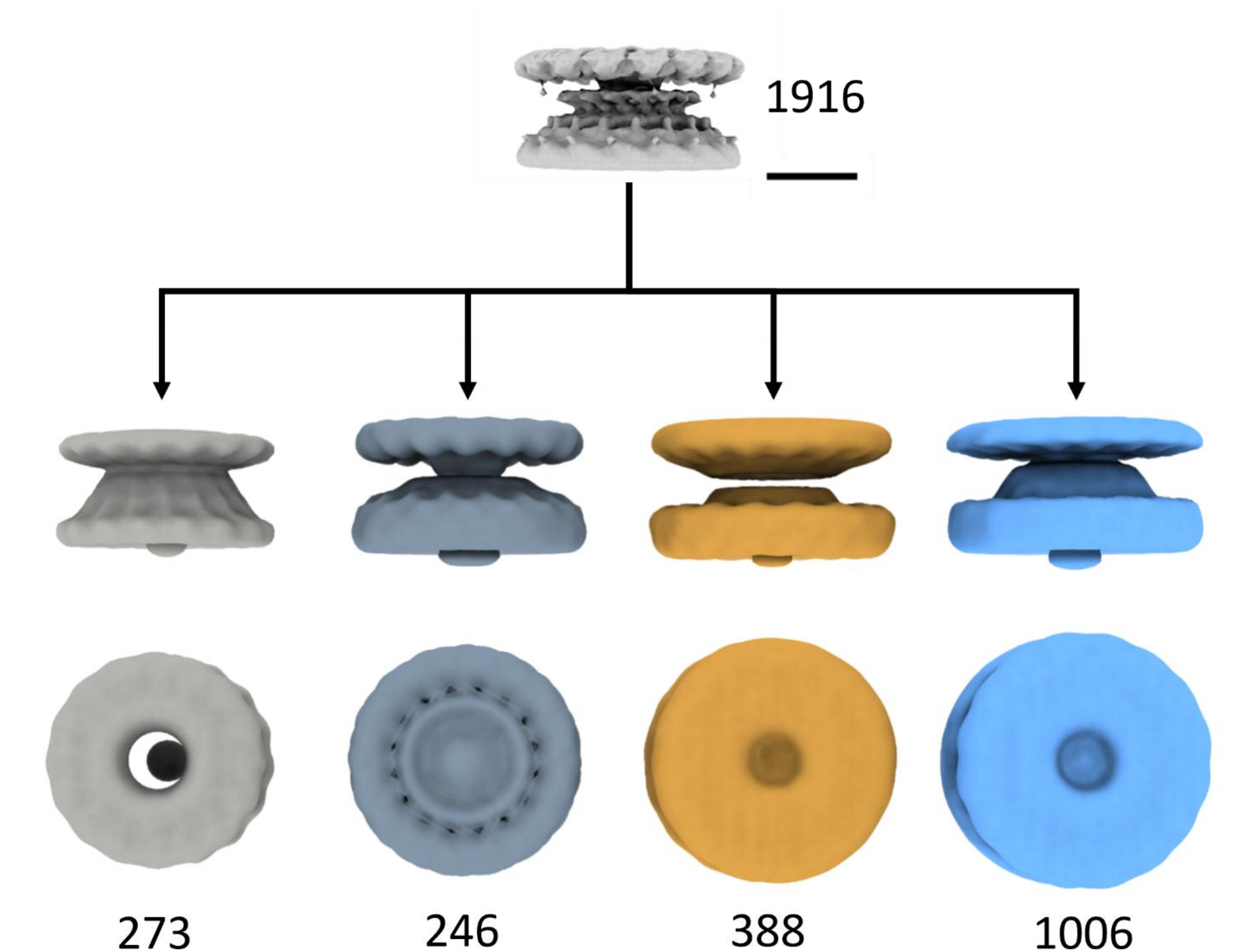
Focused alignment and classification of the Dot/Icm dome. Initial focused alignment of the dome produced a map resembling the canonical closed state. Subsequent 3-D classification yielded four stable classes. In the largest class Inf-dome-IV (n = 1,006), the dome remained closed, whereas class Inf-dome-I (n = 273) exhibited a central 4 nm pore, consistent with an open state. Scale bar - 10 nm

**Supplementary Figure 5.**
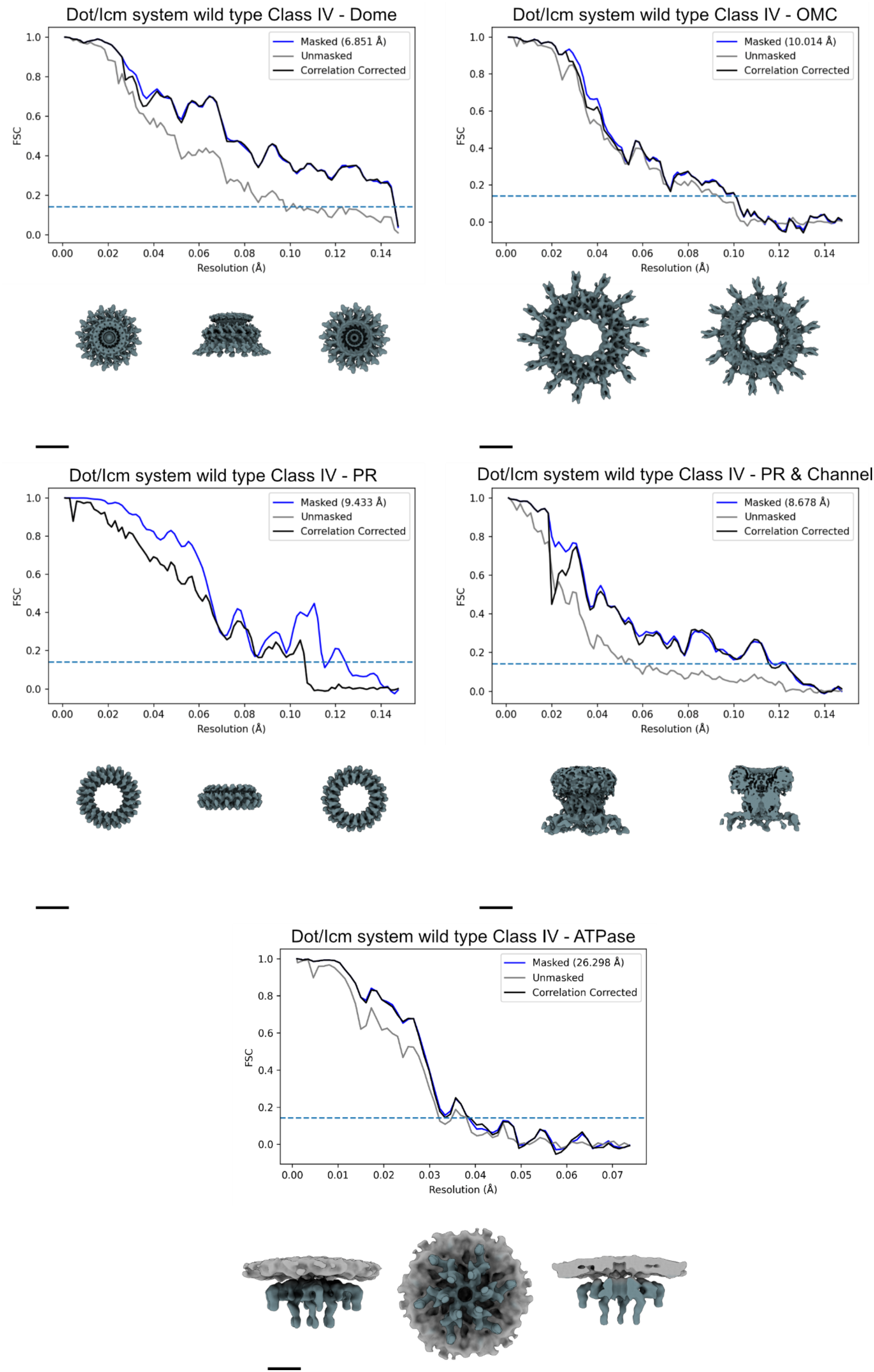
Fourier shell correlation (FSC) curves and subtomogram averages of Dot/Icm system subcomplexes obtained from Inf-dome-IV particles (n = 1006) identified via focused alignment and classification of the dome (Supplementary Figure 4). Scale bar – 10 nm

**Supplementary Figure 6.**
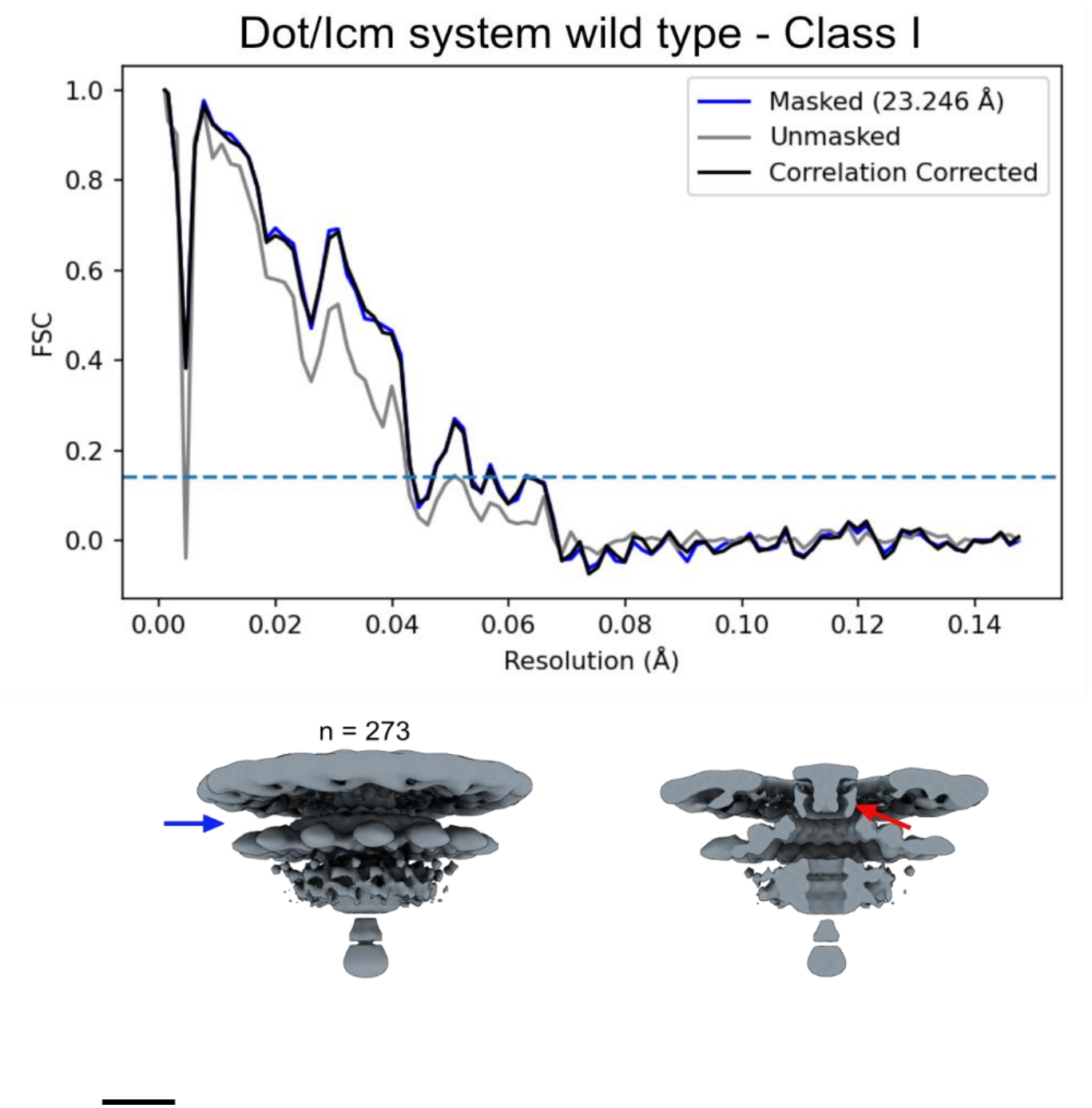
Fourier shell correlation (FSC) curve of subtomogram average generated from inf-dome-I particles shown in Supplementary Figure 4. Blue arrow shows the OMC downwards tilt of the OMC components away from the outer membrane. Red arrow shows the arches of the dome tilt backward and extended into the outer membrane (n = 273). Scale bar – 10 nm

**Supplementary Figure 7.**
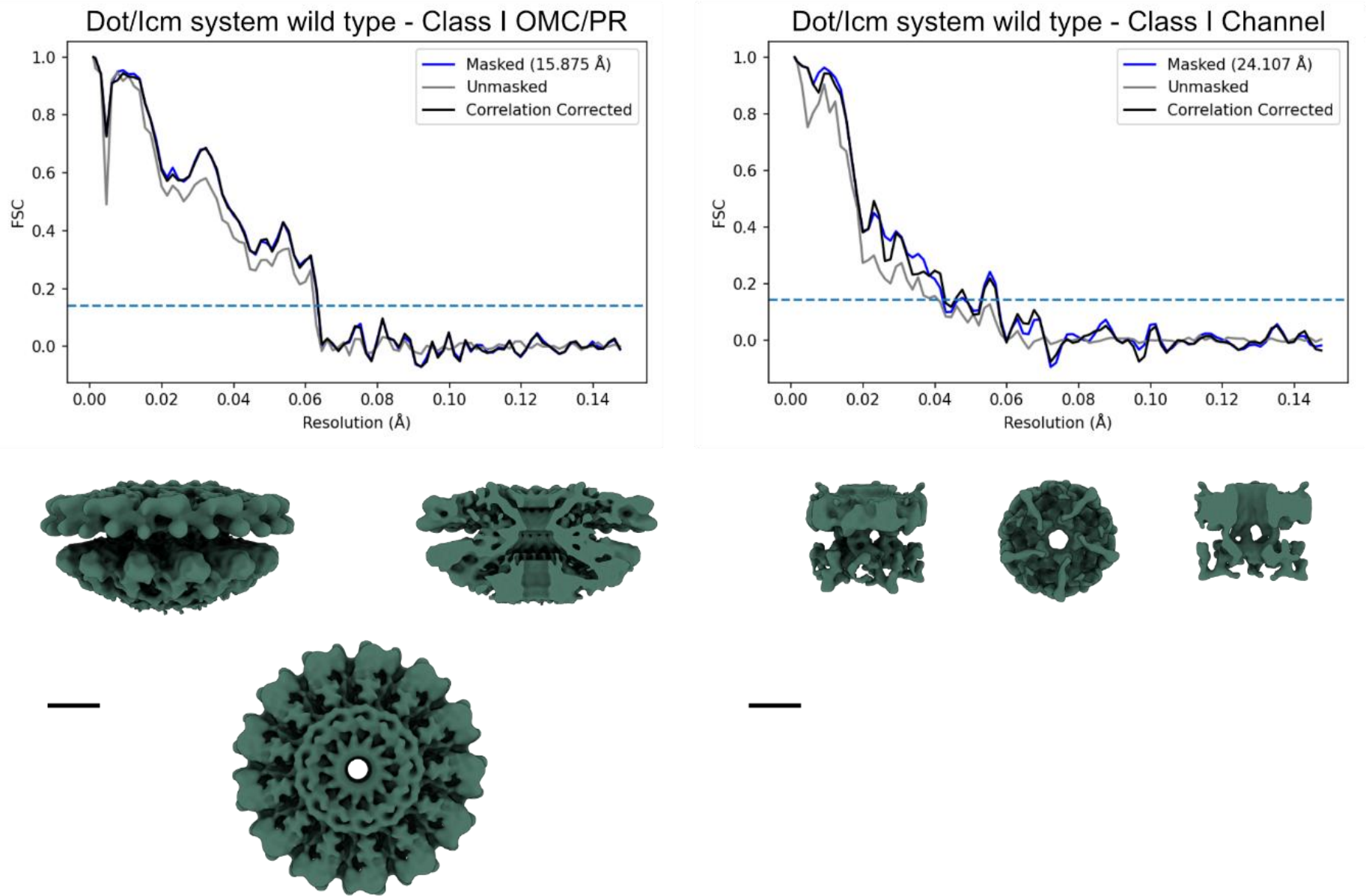
Fourier shell correlation (FSC) curves and subtomogram averages of Dot/Icm system subcomplexes obtained from inf-dome-I particles (n = 273) identified via focused alignment and classification of the dome (Supplementary Figure 4). Scale bar – 10 nm

**Supplementary Figure 8.**
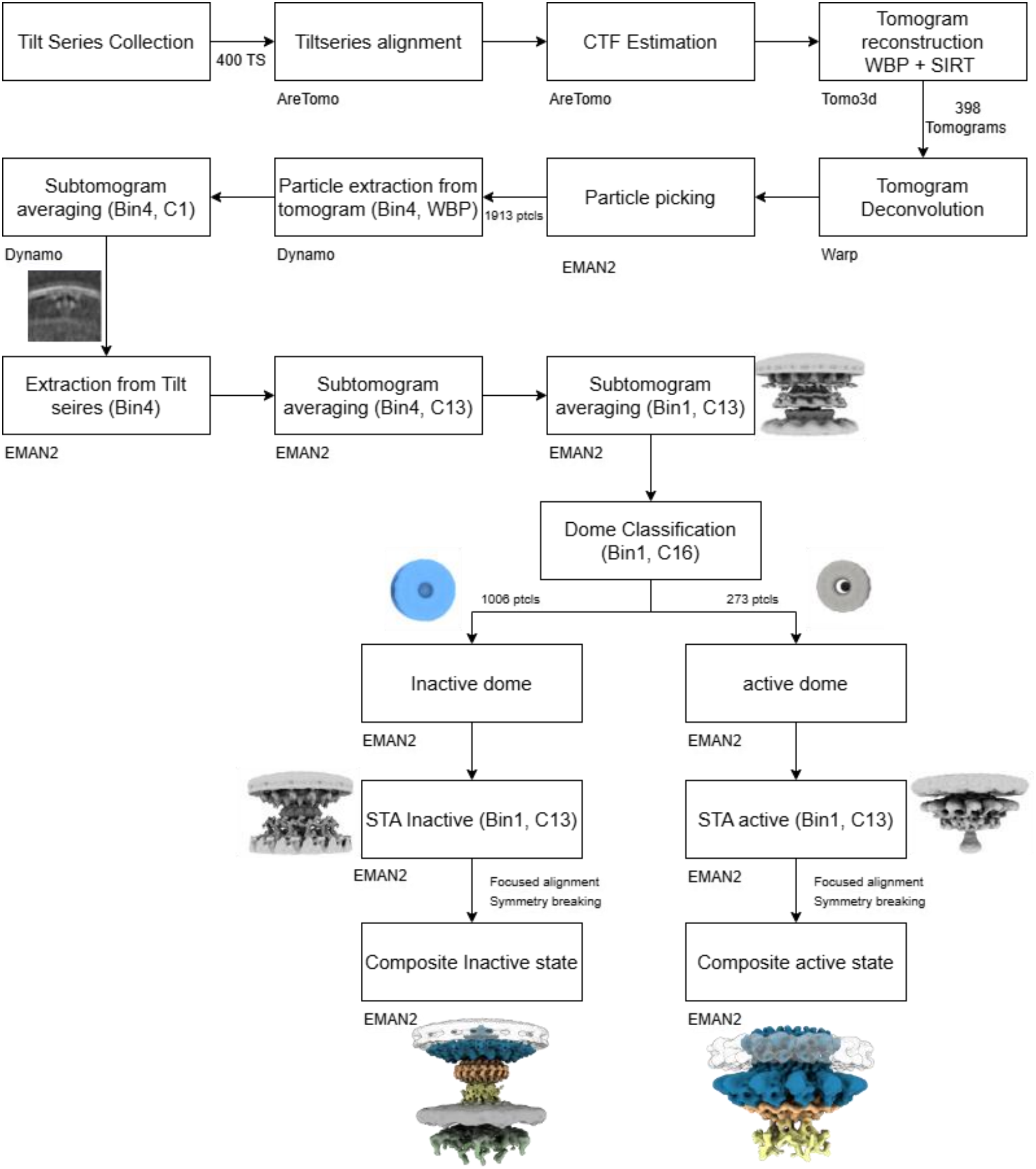
Image-processing workflow for *in situ* reconstructions of active and inactive Dot/Icm complexes. Tilt series were collected on a Titan Krios (300 kV) equipped with a 20eV energy filter using a dose-symmetric tilt scheme (2° increments, ±60°). CTF parameters were estimated with AreTomo or Eman2. Tilt series were manually aligned in Imod or automatically aligned using AreTomo 2. CTF-corrected tomograms were reconstructed at bin 4 (13.56 Å/pix) by WBP or SIRT. Dot/Icm particles were picked in EMAN2, refined in Dynamo, and returned to EMAN2 for further refinement. Subtomogram averaging in EMAN2 was performed using the per-particle per-tilt approach. Focused classification on the dome employed symmetry breaking (C16) of the bin-1 map obtained with C13 symmetry. Each sub-complex was then subjected to focused alignment and symmetry breaking according to its known symmetry, yielding the final composite structures. An identical pipeline was used in the processing of the axenic data set.

**Supplementary Figure 9.**
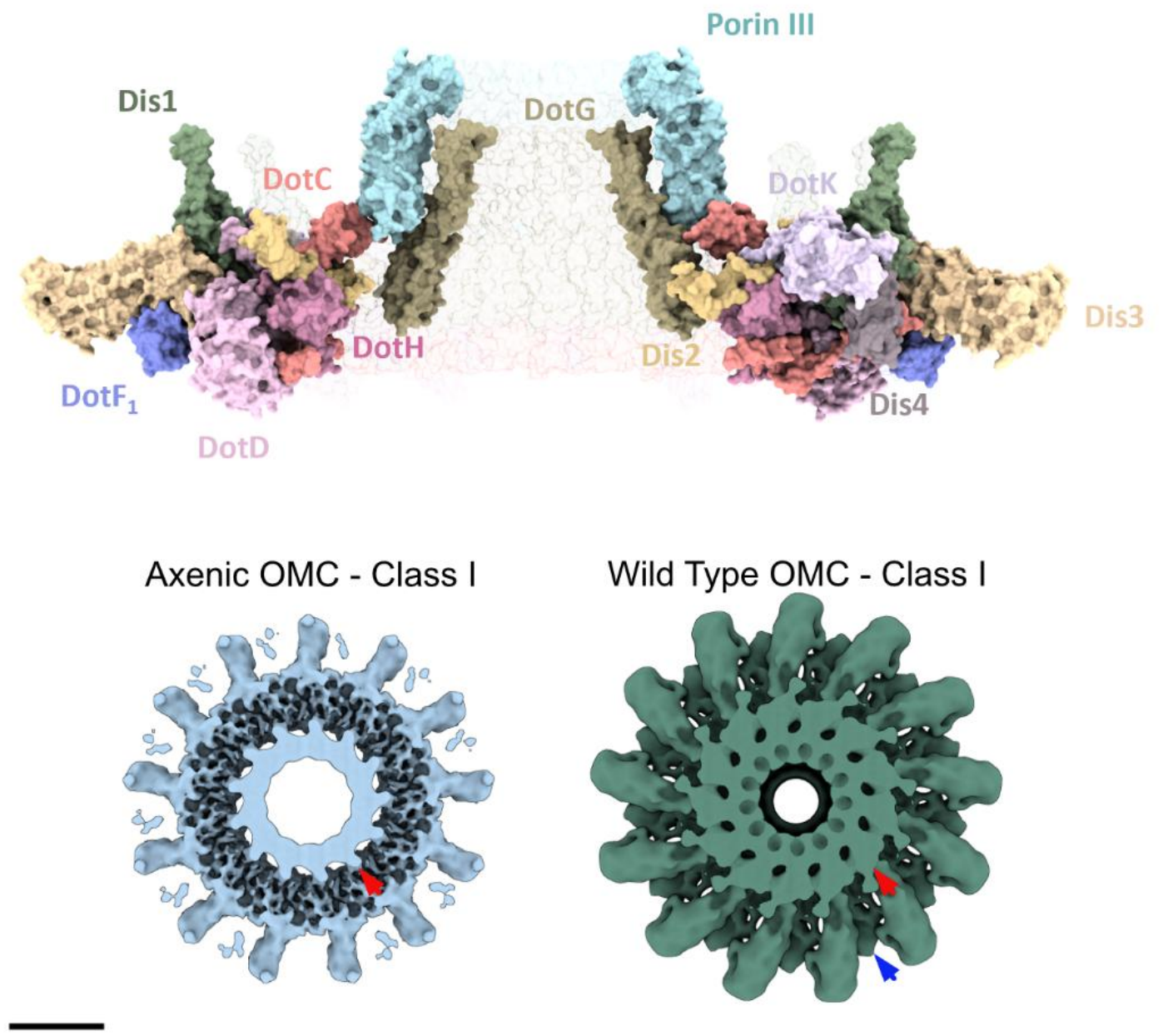
Labelled schematic of the OMC of the Dot/Icm system and comparison of outer membrane complex conformational states from inactive (inactive) and active states. Comparison of the inactive structure and active structures show that the DotC arms (Red arrows) adopted a clockwise twist, whereas in the active state the arms of DotC adopt an anticlockwise twist. The blue arrows show the bridging densities between: Scale bar – 10 nm.

**Supplementary Figure 10.**
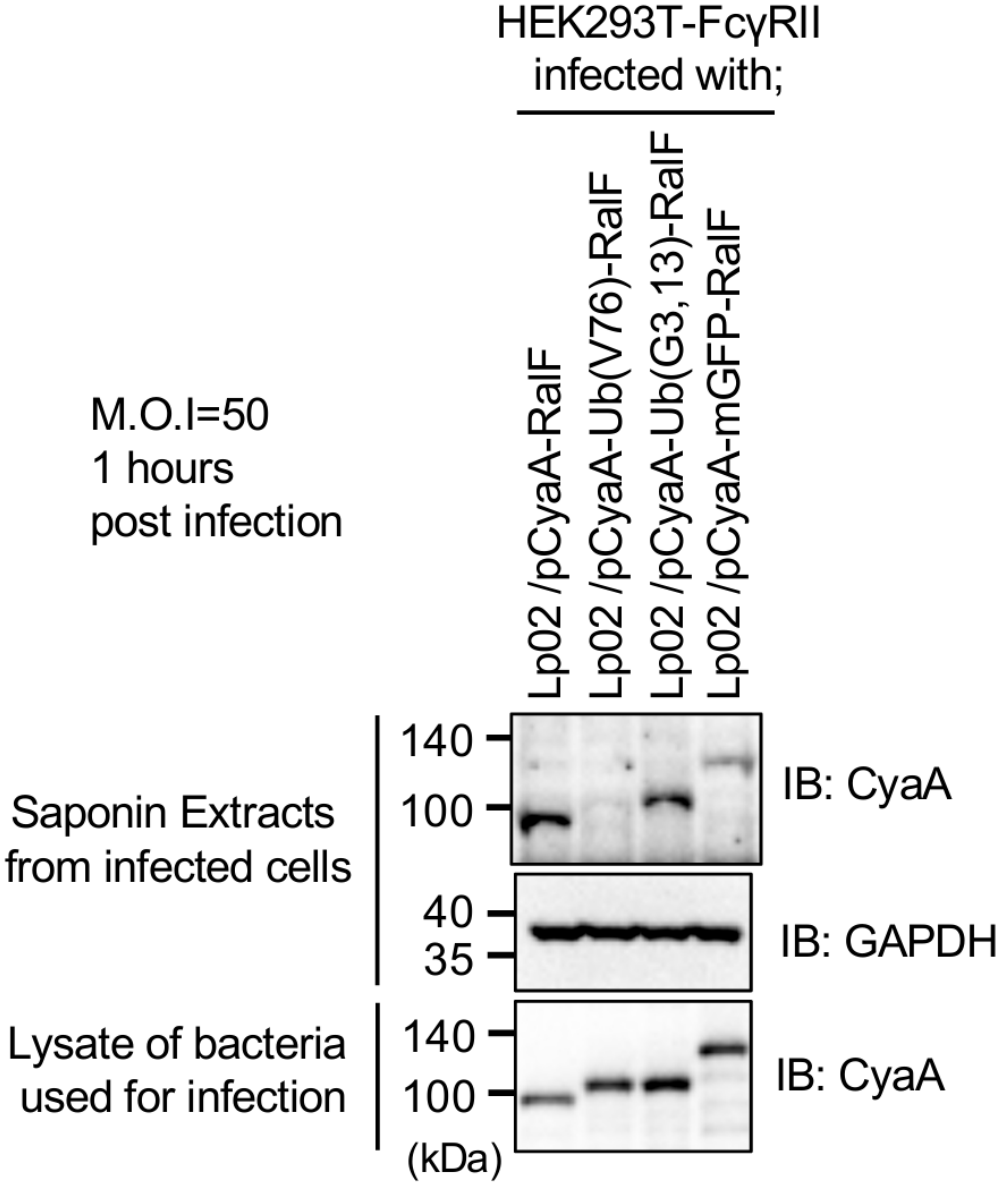
Translocation efficiency comparison of different CyaA-RalF fusion constructs by the *Legionella pneumophila* Dot/Icm complex. HEK293T-FcγRII cells were infected with *Legionella* Lp02 strains carrying either pCyaA-RalF, pCyaA-Ub(V76)-RalF, pCyaA-Ub(G3,13)-RalF, or pCyaA-mGFP-RalF at an MOI of 50. 1 hr post-infection, the HEK293T-FcγRII were selectively lysed using PBS containing 0.2% saponin to extract host cell proteins. The host extracts were concentrated using the methanol-chloroform method. The concentrated protein extracts were analysed via immunoblot using anti-CyaA and GAPDH antibodies. Translocation of the poison domain containing construct CyaA-Ub(V76)-RalF was reduced when compared to either the pCyaA-Ub(G3,13)-RalF or the CyaA-mGFP-RalF constructs. These results indicated that the Ub(V76 poison domain caused a greater reduction in translocation efficiency and was therefore the best construct to use for stalling the Dot/Icm complex.

**Supplementary Figure 11.**
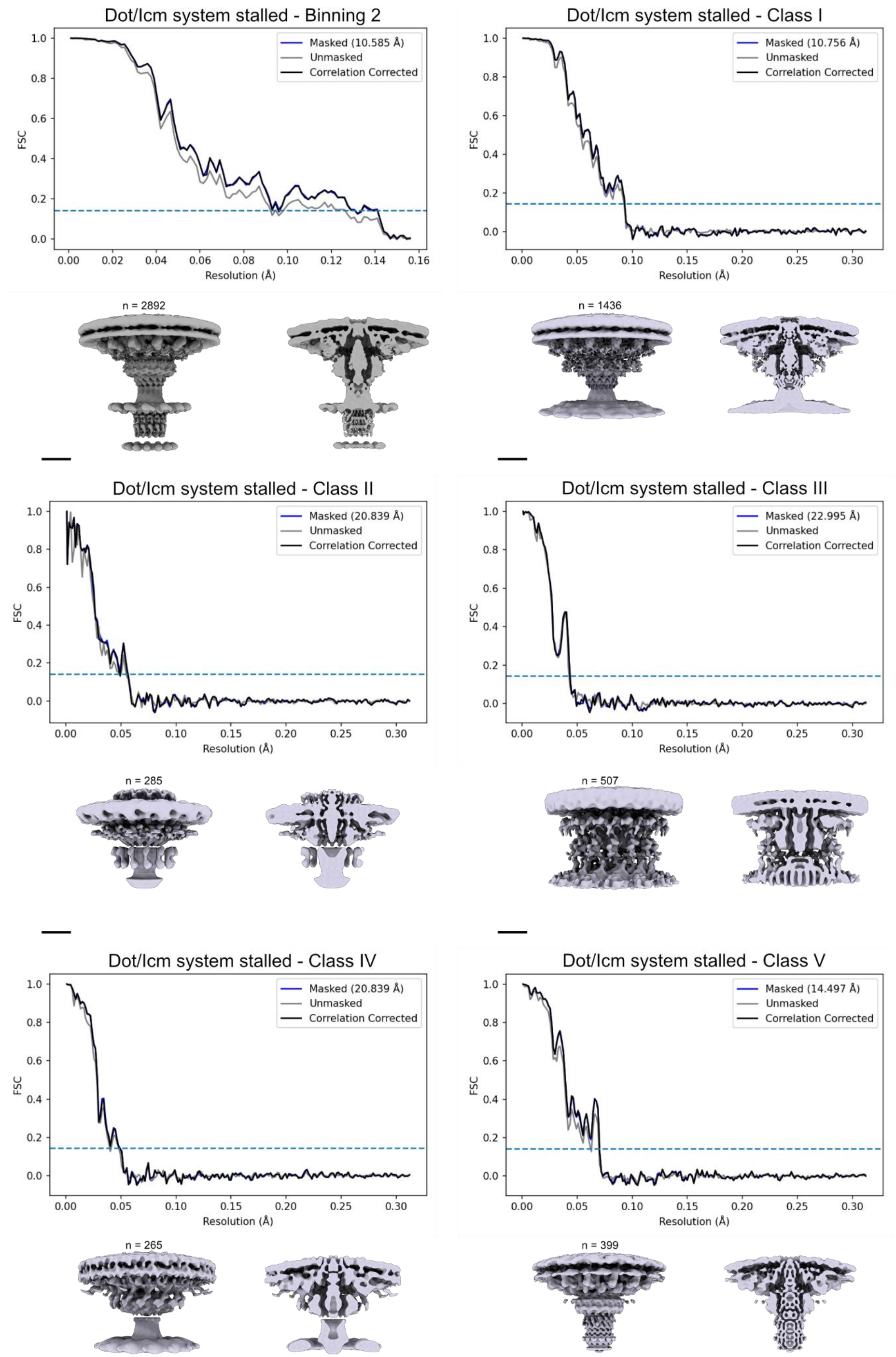
Fourier shell correlation (FSC) curves and subtomogram averages of *L. pneumophila* Dot/Icm secretion systems from a poison-domain containing mutant at macrophage interaction sites. Top left panel shows the global subtomogram average generated from all picked particles of the stalled dataset. Other panels display FSC plots and corresponding averages for the five classes (I–V) obtained from classification of the periplasmic region of the Dot/Icm system. Scale bar – 10 nm

**Supplementary Figure 12.**
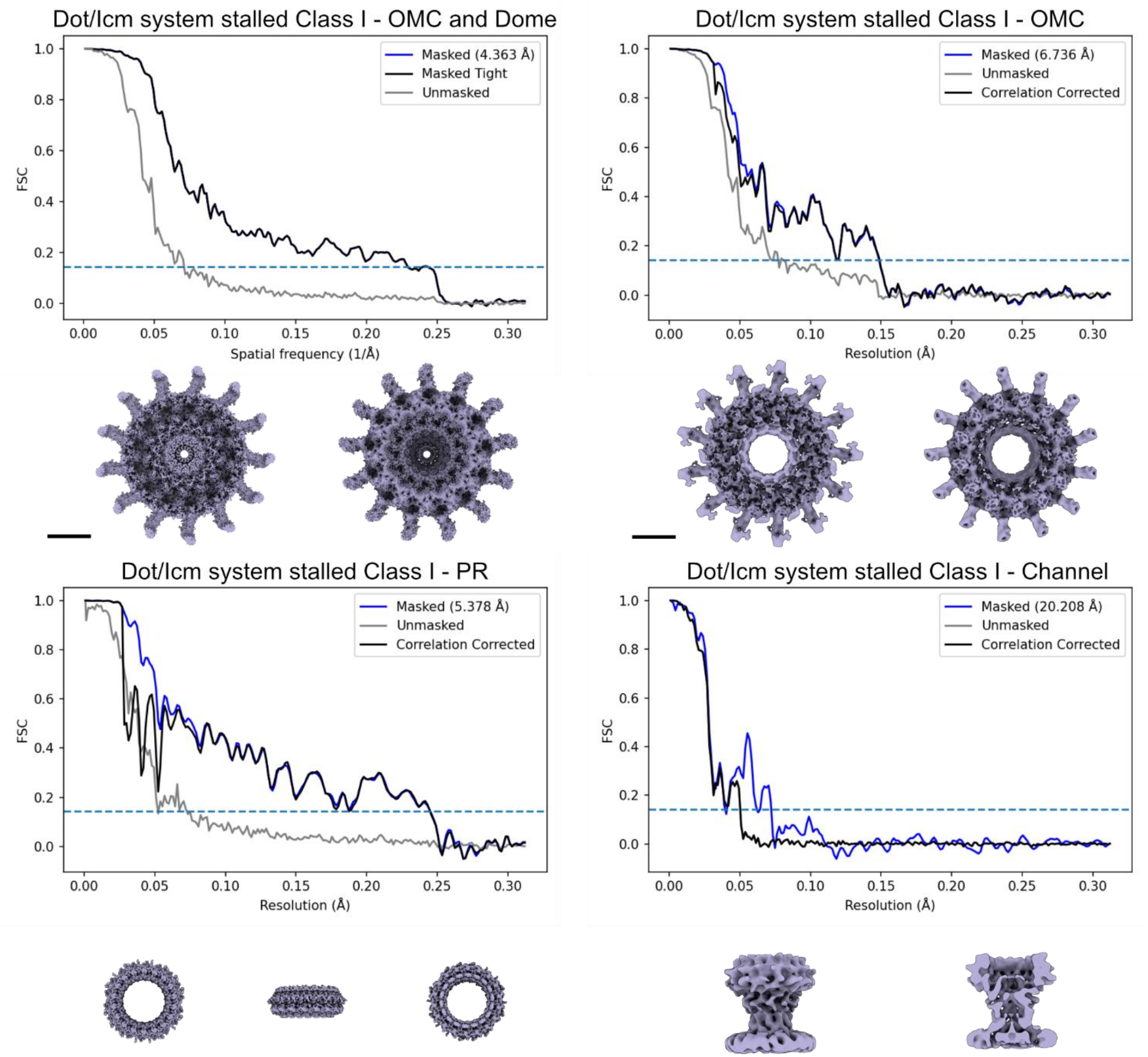
Fourier shell correlation (FSC) curves and subtomogram averages of Dot/Icm system subcomplexes obtained from Class I particles (n = 1436) identified via classification of the periplasmic region (Supplementary Figure 10). Scale bar – 10 nm

**Supplementary Figure 13.**
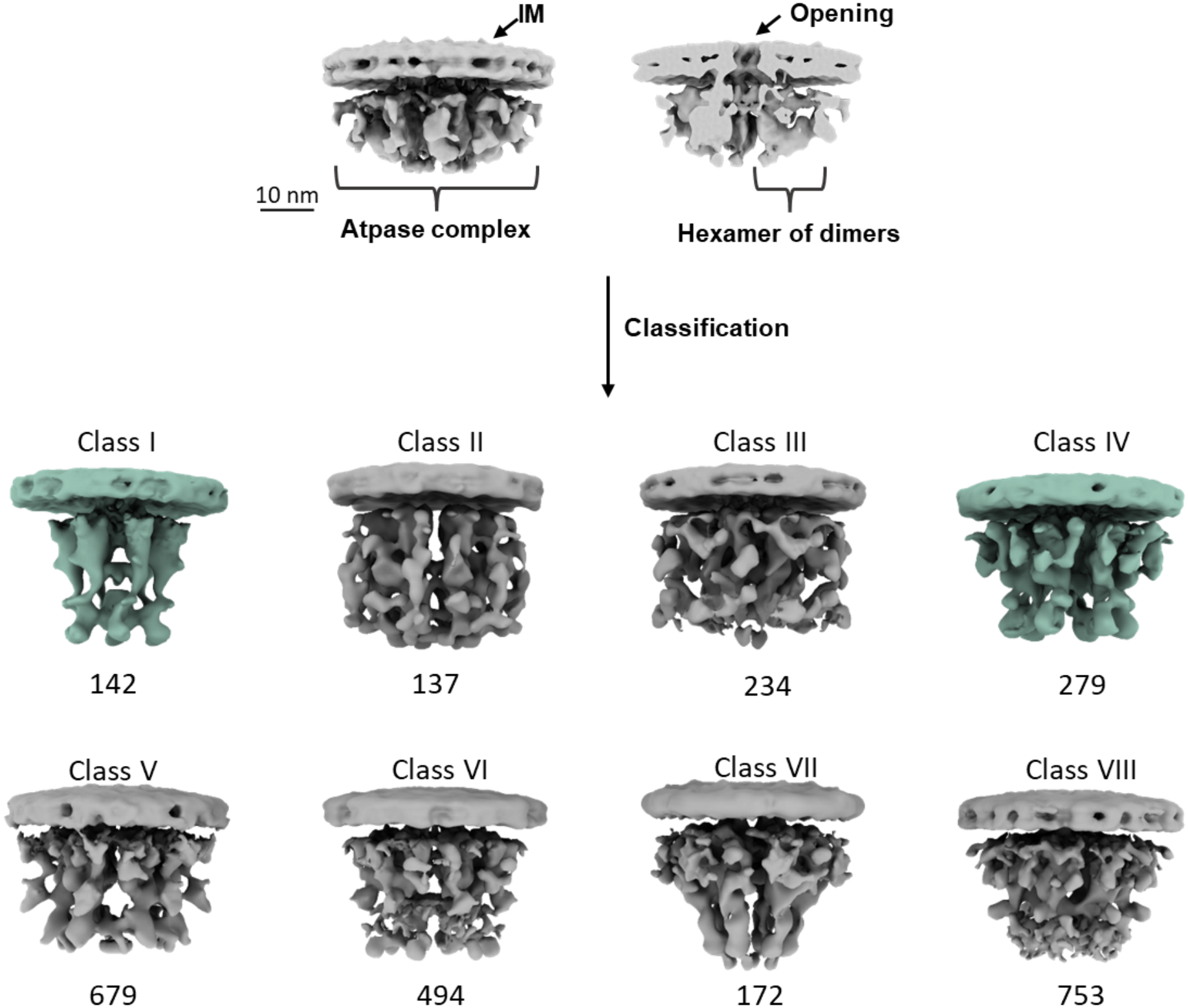
Focused alignment and classification of the Dot/Icm ATPase complex from a poison-domain containing mutants at macrophage interaction sites. Initial focused alignment of the ATPase region yielded a hexamer-of-dimers reconstruction. Subsequent 3-D classification returned several stable classes, each displaying distinct conformations of the ATPase stack.

**Supplementary Figure 14.**
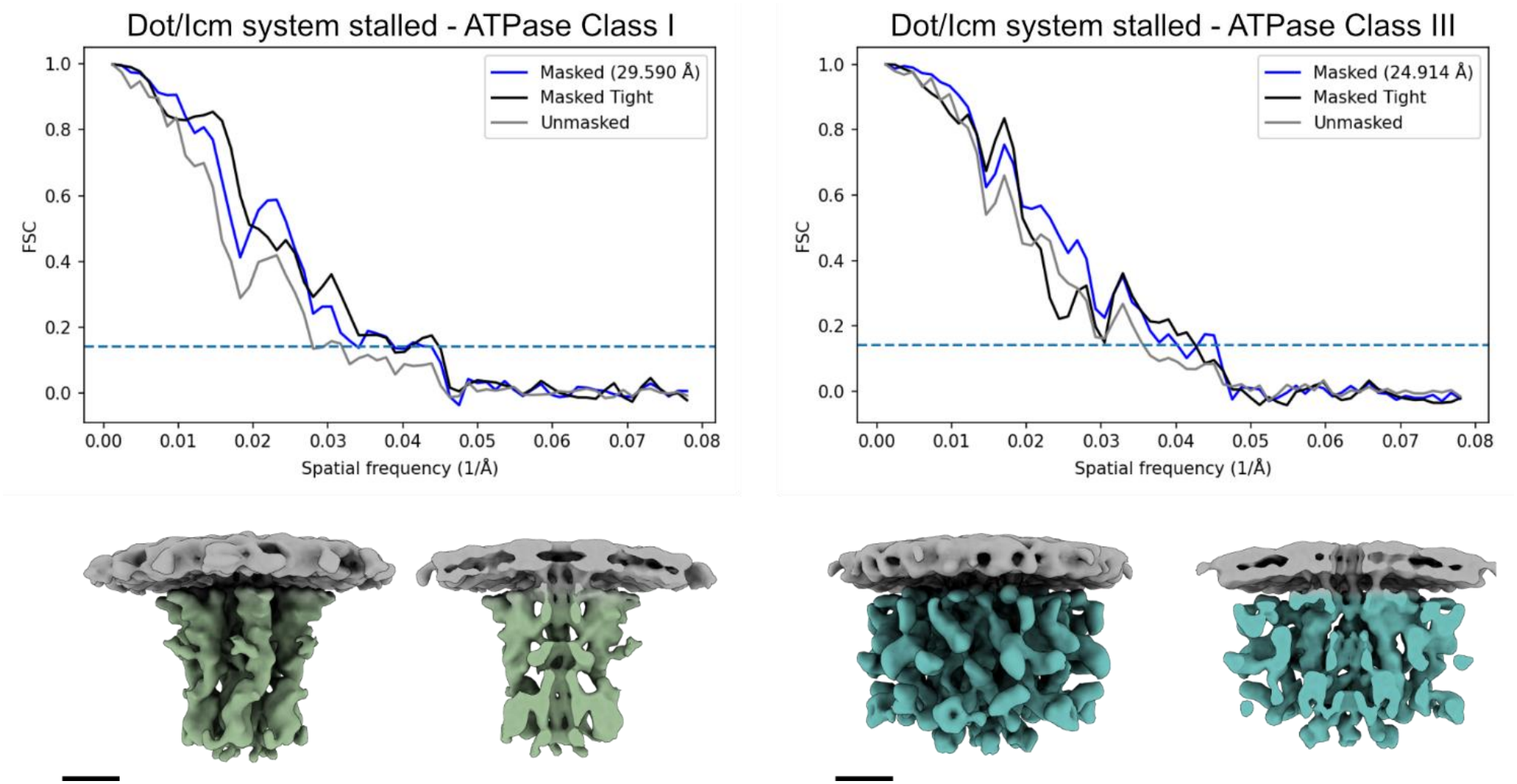
Fourier shell correlation (FSC) curves and subtomogram averages of Dot/Icm system subcomplexes obtained from Class I particles (n = 142) and Class IV (n = 279) identified via focused alignment and classification of the ATPase complex (Supplementary Figure 11). Scale bar – 10 nm

**Supplementary Figure 15.**
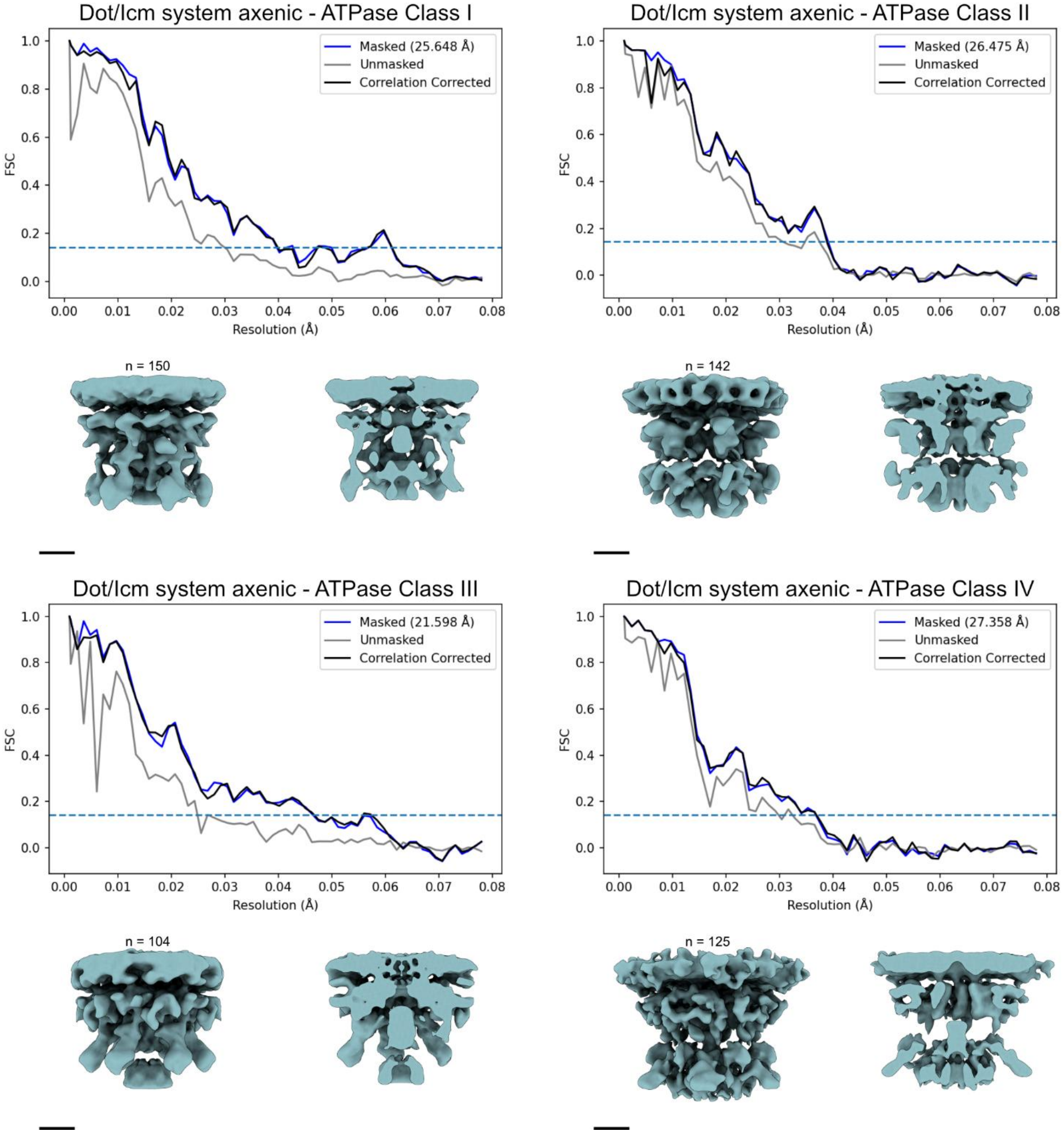
Fourier shell correlation (FSC) curves and subtomogram averages of different states of the Dot/Icm system ATPase subcomplex. Conformational states were separated via focused alignment and classification from initial alignments obtained from averaging of the ATPase subcomplex (Supplementary Figure 14). Scale bar – 10 nm

**Supplementary Figure 16.**
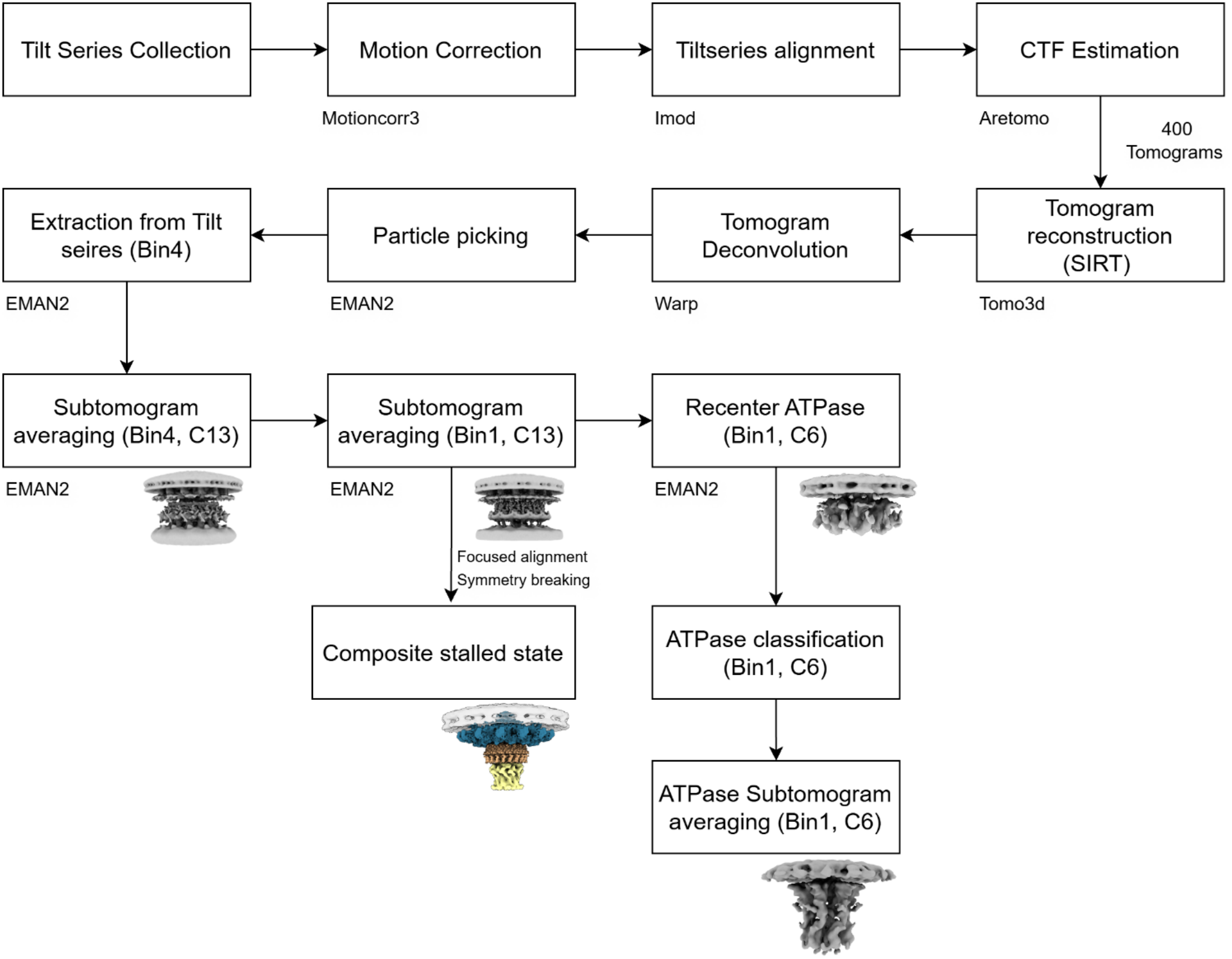
Image-processing workflow for the stalled (jammed) Dot/Icm secretion system complex. Tilt series movies were collected on a Titan Krios (300 kV) with a 20eV energy filter using a dose-symmetric scheme (3° increments, ±51°). Motion correction was performed using MotionCorr3 and CTF parameters were estimated in AreTomo2. Tilt series were manually aligned in IMOD. Bin-4 tomograms (6.41 Å/pix) were reconstructed with SIRT in Tomo3D and deconvolved in Warp. Dot/Icm particles were picked and averaged in Eman2 using the per-particle per-tilt approach. Each sub-complex then underwent focused alignment and symmetry breaking to its native symmetry, which were then used to produce the final composite maps. For the ATPase complex analysis, subtomograms were re-centred just below the inner membrane and subjected to C6 symmetry breaking, focused alignment and classification to resolve distinct ATPase conformations.

**Supplementary Figure 17.**
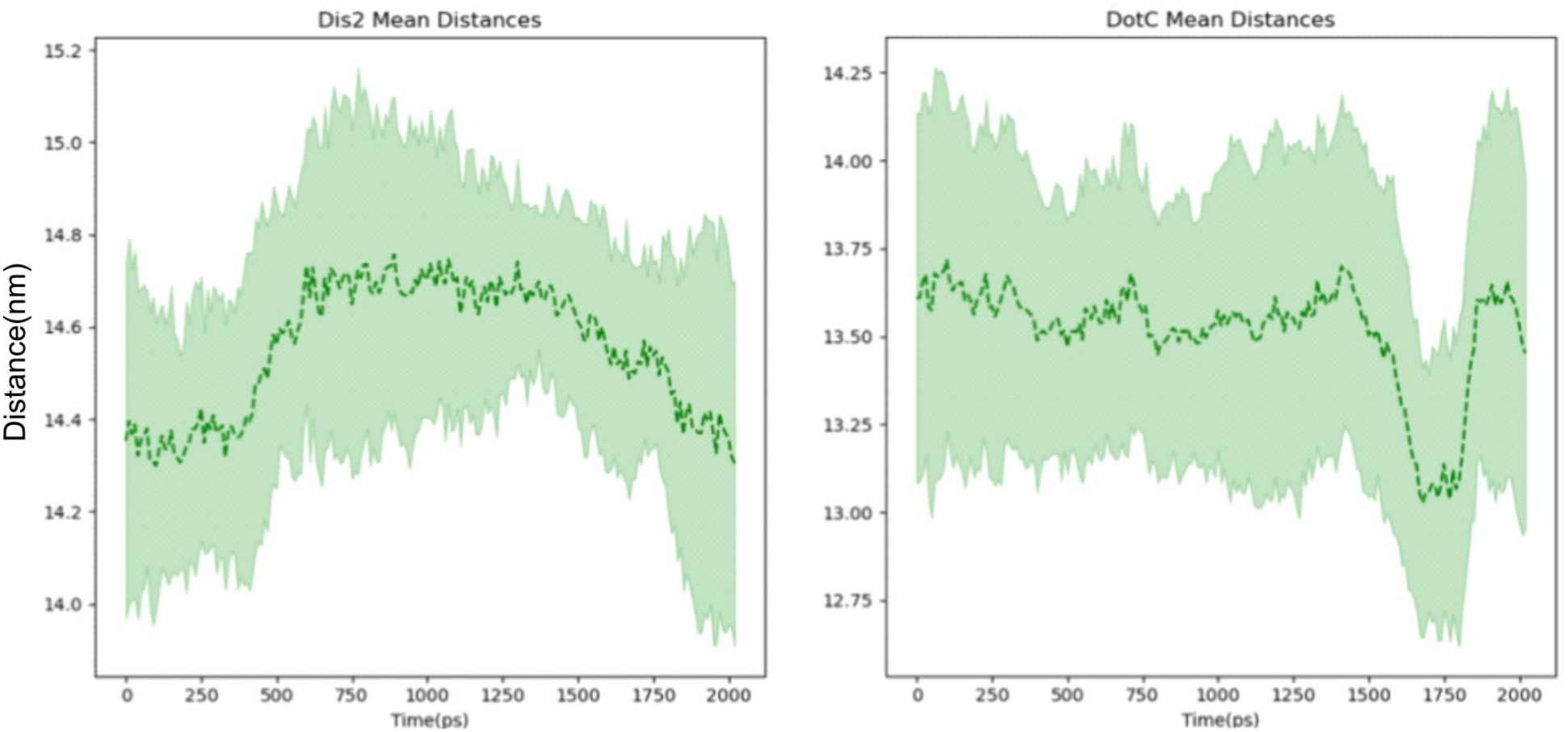
Average inter-chain diameter changes of DotC and Dis2 during steered molecular dynamics simulation of SidI translocation. The locations of these proteins are indicated in Supplementary Figure 9. **Left:** Average chain diameter distance of Dis2 over the simulated translocation of SidI. **Right:** Average chain diameter distance of DotC over the simulated translocation time. The overall diameter changes of Dis2 and DotC were less than 1 nm. In contrast to the DotG antenna projections, the relatively small diameter changes observed in DotC and Dis2 suggest that the OMC disk does not undergo widening during effector translocation

**Supplementary Figure 18.**
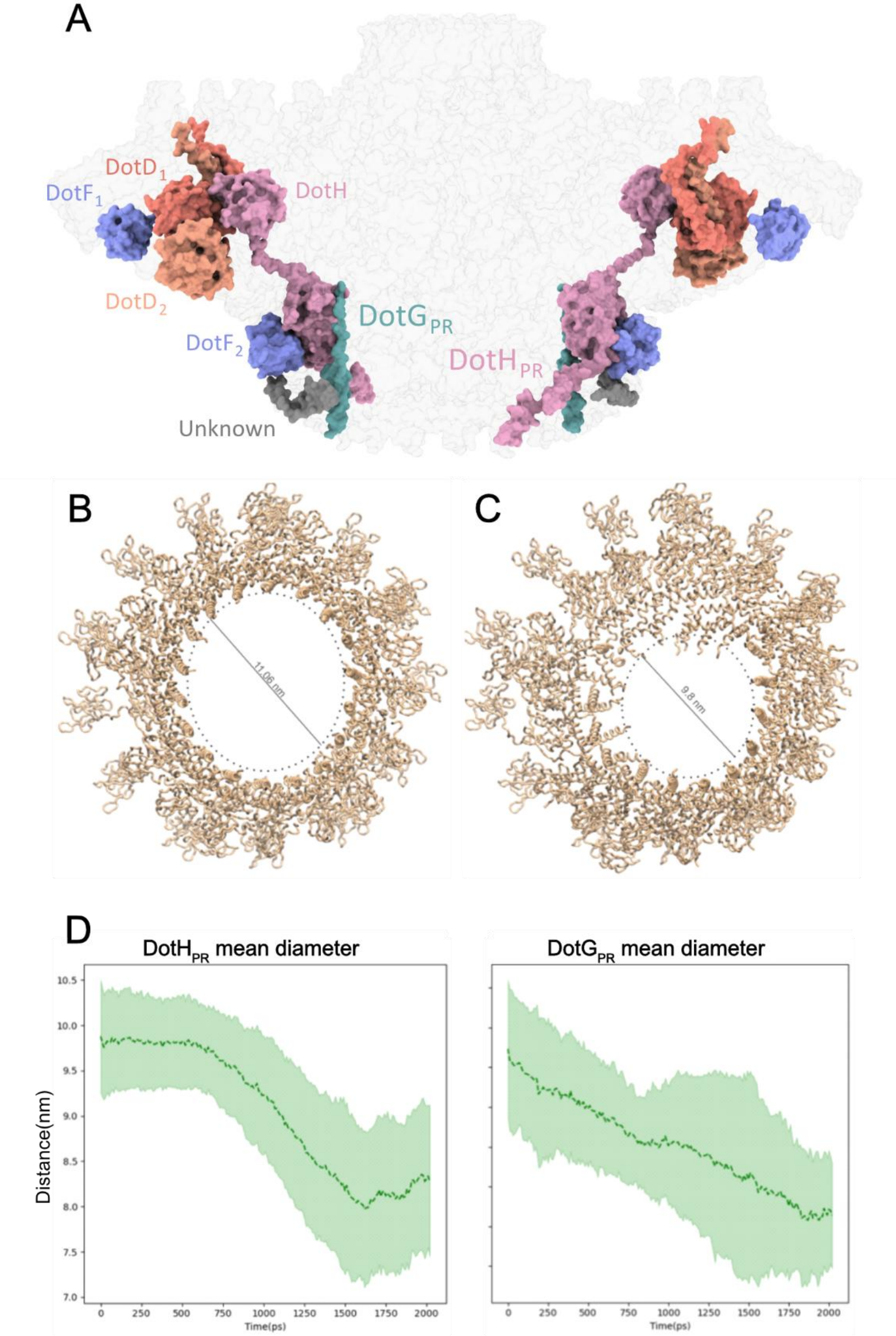
Average inter-chain diameter changes of DotG2 and DotH in the periplasmic ring (PR) during steered molecular dynamics simulation of SidI translocation. **(A)** A schematic diagram showing the locations of DotG2 and DotH subunits within the periplasmic ring used for inter-chain distance measurements. **(B)** Top view of the periplasmic ring prior to translocation simulation, showing a lumen diameter of 11.0 nm. **(C)** Top view of the periplasmic ring during SidI simulated translocation, showing a reduced lumen diameter of 9.8 nm. **(D)** Average inter-chain diameter changes of DotH and DotG2 during steered molecular dynamics simulation of SidI translocation. During simulated translocation of SidI, the average inter-chain diameter dropped by approximately 1.5 nm, which could account for the overall reduction in lumen diameter shown in (C). This observation is further corroborated by subtomogram averaging of active Dot/Icm systems (Figure 2). The contraction of the PR lumen may reflect a conformational change required to facilitate effector translocation.

**Supplementary Figure 19.**
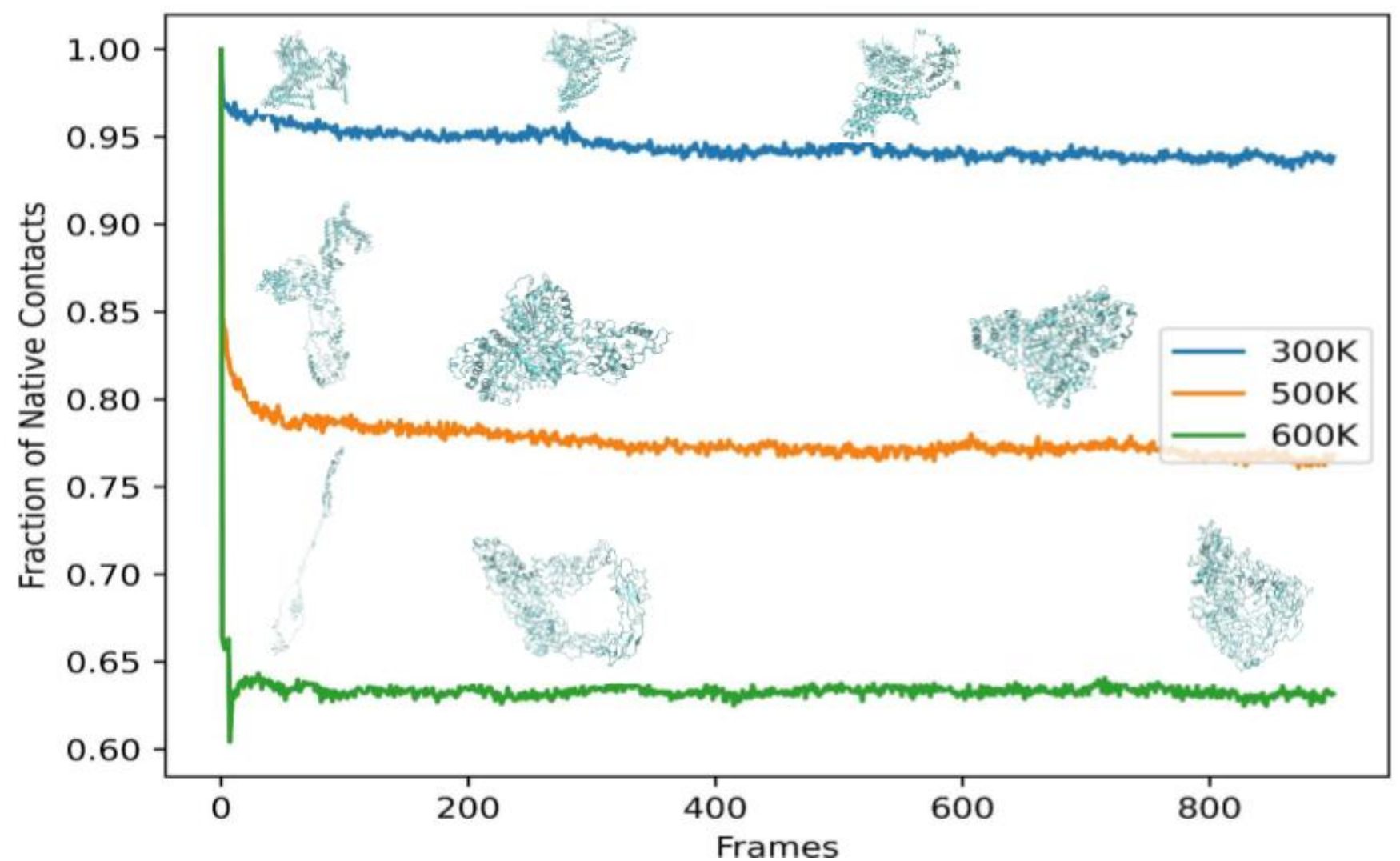
Fraction of native contacts for SidI at different temperatures, and some representative structures

---

**Supplementary Table 1.** Cryo-ET data collection parameters.

| **Parameter** | **WT Infecting** | **Axenic** | **stalled infecting** |
|---|---|---|---|
| Magnification | ×26,000 | ×56,000 | ×56,000 |
| Pixel size (Å/pix) | 3.39 | 1.60 | 1.60 |
| Tilt range | ±60° | ±51° | ±51° |
| Tilt increment | 2° | 3° | 3° |
| Defocus (µm) | −8 | −4 | −4 |
| Per-tilt fluence (e<sup>−</sup>/Å<sup>2</sup>) | 1.97 | 3.43 | 3.43 |
| Cumulative fluence (e<sup>−</sup>/Å<sup>2</sup>) | 120 | 120 | 120 |

## References

1. C. E. Alvarez-Martinez, P. J. Christie, Biological Diversity of Prokaryotic Type IV Secretion Systems. Microbiol Mol Biol Rev 73, 775–808 (2009).

2. P. J. Christie, L. G. Valero, C. Buchrieser, Biological Diversity and Evolution of Type IV Secretion Systems. Curr Top Microbiol Immunol 413, 1–30 (2017).

3. E. Grohmann, P. J. Christie, G. Waksman, S. Backert, Type IV secretion in Gram-negative and Gram-positive bacteria. Mol Microbiol 107, 455–471 (2018).

4. M. J. Sheedlo, M. D. Ohi, D. B. Lacy, T. L. Cover, Molecular architecture of bacterial type IV secretion systems. PLOS Pathogens 18, e1010720 (2022).

5. D. Ghosal, Y.-W. Chang, K. C. Jeong, J. P. Vogel, G. J. Jensen, In situ structure of the Legionella Dot/Icm type IV secretion system b y electron cryotomography. EMBO reports 18, 726–732 (2017).

6. Y.-W. Chang, C. L. Shaffer, L. A. Rettberg, D. Ghosal, G. J. Jensen, In Vivo Structures of the Helicobacter pylori cag Type IV Secretion System. Cell Rep 23, 673–681 (2018).

7. D. Ghosal, K. C. Jeong, Y.-W. Chang, J. Gyore, L. Teng, A. Gardner, J. P. Vogel, G. J. Jensen, Molecular architecture, polar targeting and biogenesis of the Legionel la Dot/Icm T4SS. Nature Microbiology 4, 1173–1182 (2019).

8. P. Dutka, Y. Liu, S. Maggi, D. Ghosal, J. Wang, P. P. Damke, S. D. Carter, W. Zhao, S. Vijayrajratnam, J. P. Vogel, C. L. Shaffer, G. J. Jensen, In situ molecular organization and heterogeneity of the Legionella Dot/Icm T4SS. FEBS Lett 600, 1589–1604 (2026).

9. S. Vijayrajratnam, S. Milek, S. Maggi, K. Ashen, M. Ferrell, A. Hasanovic, A. Holgerson, S. Kannaiah, M. Singh, D. Ghosal, G. J. Jensen, J. P. Vogel, Membrane association and polar localization of the Legionella pneum ophila T4SS DotO ATPase mediated by two nonredundant receptors. Proceedings of the National Academy of Sciences 121, e2401897121 (2024).

10. J. Yue, S. Heydari, D. Park, D. Chetrit, S. Tachiyama, W. Guo, J. M. Botting, S. Wu, C. R. Roy, J. Liu, In situ structures of the Legionella Dot/Icm T4SS identify the DotA–Ic mX complex as the gatekeeper for effector translocation. Proceedings of the National Academy of Sciences 122, e2516300122 (2025).

11. K. Macé, A. K. Vadakkepat, A. Redzej, N. Lukoyanova, C. Oomen, N. Braun, M. Ukleja, F. Lu, T. R. D. Costa, E. V. Orlova, D. Baker, Q. Cong, G. Waksman, Cryo-EM structure of a type IV secretion system. Nature 607, 191–196 (2022).

12. M. J. Sheedlo, C. L. Durie, J. M. Chung, L. Chang, J. Roberts, M. Swanson, D. B. Lacy, M. D. Ohi, Cryo-EM reveals new species-specific proteins and symmetry elements in the Legionella pneumophila Dot/Icm T4SS. eLife 10, e70427 (2021).

13. B. Hu, P. Khara, P. J. Christie, Structural bases for F plasmid conjugation and F pilus biogenesis in E scherichia coli. Proceedings of the National Academy of Sciences 116, 14222–14227 (2019).

14. D. C. Shepherd, M. Kaplan, N. Vankadari, K. W. Kim, C. L. Larson, P. Dutka, P. A. Beare, E. Krzymowski, R. A. Heinzen, G. J. Jensen, D. Ghosal, Morphological remodeling of Coxiella burnetii during its biphasic deve lopmental cycle revealed by cryo-electron tomography. iScience 26 (2023).

15. K. Macé, A. K. Vadakkepat, A. Redzej, N. Lukoyanova, C. Oomen, N. Braun, M. Ukleja, F. Lu, T. R. D. Costa, E. V. Orlova, D. Baker, Q. Cong, G. Waksman, Cryo-EM structure of a type IV secretion system. Nature 607, 191–196 (2022).

16. S. Kreida, A. Narita, M. D. Johnson, E. I. Tocheva, A. Das, D. Ghosal, G. J. Jensen, Cryo-EM structure of the Agrobacterium tumefaciens T4SS-associated T-pilus reveals stoichiometric protein-phospholipid assembly. Structure 31, 385–394.e4 (2023).

17. H. H. Low, F. Gubellini, A. Rivera-Calzada, N. Braun, S. Connery, A. Dujeancourt, F. Lu, A. Redzej, R. Fronzes, E. V. Orlova, G. Waksman, Structure of a type IV secretion system. Nature 508, 550–553 (2014).

18. C. L. Durie, M. J. Sheedlo, J. M. Chung, B. G. Byrne, M. Su, T. Knight, M. Swanson, D. B. Lacy, M. D. Ohi, Structural analysis of the Legionella pneumophila Dot/Icm type IV secretion system core complex. eLife 9, e59530 (2020).

19. J. Yue, S. Heydari, D. Park, D. Chetrit, S. Tachiyama, W. Guo, J. M. Botting, S. Wu, C. R. Roy, J. Liu, In situ structures of the Legionella Dot/Icm T4SS identify the DotA–IcmX complex as the gatekeeper for effector translocation. Proceedings of the National Academy of Sciences 122, e2516300122 (2025).

20. D. Ghosal, Y.-W. Chang, K. C. Jeong, J. P. Vogel, G. J. Jensen, In situ structure of the Legionella Dot/Icm type IV secretion system by electron cryotomography. EMBO reports 18, 726–732 (2017).

21. D. Park, D. Chetrit, B. Hu, C. R. Roy, J. Liu, Analysis of Dot/Icm Type IVB Secretion System Subassemblies by Cryoelectron Tomography Reveals Conformational Changes Induced by DotB Binding. mBio 11, e03328–19 (2020).

22. X. Charpentier, J. E. Gabay, M. Reyes, J. W. Zhu, A. Weiss, H. A. Shuman, Chemical Genetics Reveals Bacterial and Host Cell Functions Critical for Type IV Effector Translocation by Legionella pneumophila. PLOS Pathogens 5, e1000501 (2009).

23. D. Ghosal, K. C. Jeong, Y.-W. Chang, J. Gyore, L. Teng, A. Gardner, J. P. Vogel, G. J. Jensen, Molecular architecture, polar targeting and biogenesis of the Legionella Dot/Icm T4SS. Nat Microbiol 4, 1173–1182 (2019).

24. D. Böck, D. Hüsler, B. Steiner, J. M. Medeiros, A. Welin, K. A. Radomska, W.-D. Hardt, M. Pilhofer, H. Hilbi, The Polar Legionella Icm/Dot T4SS Establishes Distinct Contact Sites with the Pathogen Vacuole Membrane. mBio 12, e02180–21 (2021).

25. J. Yue, S. Heydari, D. Park, D. Chetrit, S. Tachiyama, W. Guo, J. M. Botting, S. Wu, C. R. Roy, J. Liu, In-situ structures of the Legionella Dot/Icm T4SS identify the DotA-IcmX complex as the gatekeeper for effector translocation. bioRxiv [Preprint] (2025). 10.1101/2025.06.23.660953.

26. Y. Akeda, J. E. Galán, Chaperone release and unfolding of substrates in type III secretion. Nature 437, 911–915 (2005).

27. S. B. Van Engelenburg, A. E. Palmer, Imaging type-III secretion reveals dynamics and spatial segregation of Salmonella effectors. Nat Methods 7, 325–330 (2010).

28. M.-A. LeBlanc, M. R. Fink, T. T. Perkins, M. C. Sousa, Type III secretion system effector proteins are mechanically labile. Proceedings of the National Academy of Sciences 118, e2019566118 (2021).

29. W. M. Amyot, D. deJesus, R. R. Isberg, Poison Domains Block Transit of Translocated Substrates via the Legionella pneumophila Icm/Dot System. Infection and Immunity 81, 3239–3252 (2013).

30. M.-J. Kwak, J. D. Kim, H. Kim, C. Kim, J. W. Bowman, S. Kim, K. Joo, J. Lee, K. S. Jin, Y.-G. Kim, N. K. Lee, J. U. Jung, B.-H. Oh, Architecture of the type IV coupling protein complex of Legionella pneumophila. Nat Microbiol 2, 1–13 (2017).

31. A. Meir, K. Macé, N. Lukoyanova, D. Chetrit, M. K. Hospenthal, A. Redzej, C. Roy, G. Waksman, Mechanism of effector capture and delivery by the type IV secretion system from Legionella pneumophila. Nat Commun 11, 2864 (2020).

32. M. J. Sheedlo, C. L. Durie, J. M. Chung, L. Chang, J. Roberts, M. Swanson, D. B. Lacy, M. D. Ohi, Cryo-EM reveals new species-specific proteins and symmetry elements in the Legionella pneumophila Dot/Icm T4SS. eLife 10, e70427 (2021).

33. S. C. Tran, M. S. McClain, T. L. Cover, Role of the CagY antenna projection in Helicobacter pylori Cag type IV secretion system activity. Infection and Immunity 91, e00150–23 (2023).

34. X. Liu, P. Khara, M. L. Baker, P. J. Christie, B. Hu, Structure of a type IV secretion system core complex encoded by multi-drug resistance F plasmids. Nat Commun 13, 379 (2022).

35. B. Hu, P. Khara, P. J. Christie, Structural bases for F plasmid conjugation and F pilus biogenesis in Escherichia coli. Proceedings of the National Academy of Sciences 116, 14222–14227 (2019).

36. D. S. Goodsell, A. J. Olson, Structural Symmetry and Protein Function. Annual Review of Biophysics 29, 105–153 (2000).

37. T. Perica, J. A. Marsh, F. L. Sousa, E. Natan, L. J. Colwell, S. E. Ahnert, S. A. Teichmann, The emergence of protein complexes: quaternary structure, dynamics and allostery. Biochem Soc Trans 40, 475–491 (2012).

38. P. Dutka, Y. Liu, S. Maggi, D. Ghosal, J. Wang, S. D. Carter, W. Zhao, S. Vijayrajratnam, J. P. Vogel, G. J. Jensen, Structure and Function of the Dot/Icm T4SS. bioRxiv [Preprint] (2023). 10.1101/2023.03.22.533729.

39. B. Hu, P. Khara, L. Song, A. S. Lin, A. E. Frick-Cheng, M. L. Harvey, T. L. Cover, P. J. Christie, In Situ Molecular Architecture of the Helicobacter pylori Cag Type IV Secretion System. mBio 10 (2019).

40. A. Jurik, E. Haußer, S. Kutter, I. Pattis, S. Praßl, E. Weiss, W. Fischer, The Coupling Protein Cagβ and Its Interaction Partner CagZ Are Required for Type IV Secretion of the Helicobacter pylori CagA Protein. Infect Immun 78, 5244–5251 (2010).

41. X. Wu, Y. Zhao, H. Zhang, W. Yang, J. Yang, L. Sun, M. Jiang, Q. Wang, Q. Wang, X. Ye, X. Zhang, Y. Wu, Mechanism of regulation of the Helicobacter pylori Cagβ ATPase by CagZ. Nat Commun 14, 479 (2023).

42. A. S. Lin, S. D. R. Dooyema, A. E. Frick-Cheng, M. L. Harvey, G. Suarez, J. T. Loh, W. H. McDonald, M. S. McClain, R. M. Peek, T. L. Cover, Bacterial Energetic Requirements for Helicobacter pylori Cag Type IV Secretion System-Dependent Alterations in Gastric Epithelial Cells. Infect Immun 88, e00790–19 (2020).

43. D. Chetrit, C. R. Roy, E. Karatekin, Type IV Secretion System Drives Lipid Mixing. bioRxiv [Preprint] (2026). 10.64898/2026.01.14.699567.

44. T. Kitao, R. Iida, H. Kondo, Y. Miura, H. Taka, S. Kiiru, T. Okamoto, K. Arasaki, H. Higashi, T. Kubori, H. Nagai, Legionella employs the multimodal ubiquitination of Sec22b to modulate SNARE pairing. iScience 29 (2026).

45. D. Wessel, U. I. Flügge, A method for the quantitative recovery of protein in dilute solution in the presence of detergents and lipids. Analytical Biochemistry 138, 141–143 (1984).

46. N. Flaugnatti, L. Journet, “Identification of Effectors: Precipitation of Supernatant Material” in Bacterial Protein Secretion Systems: Methods and Protocols, L. Journet, E. Cascales, Eds. (Springer, New York, NY, 2017; 10.1007/978-1-4939-7033-9_31), pp. 459–464.

47. J. Jiménez de la Morena, P. Conesa, Y. C. Fonseca, F. P. de Isidro-Gómez, D. Herreros, E. Fernández-Giménez, D. Strelak, E. Moebel, T. O. Buchholz, F. Jug, A. Martinez-Sanchez, M. Harastani, S. Jonic, J. J. Conesa, A. Cuervo, P. Losana, I. Sánchez, M. Iceta, L. del Cano, M. Gragera, R. Melero, G. Sharov, D. Castaño-Díez, A. Koster, J. G. Piccirillo, J. L. Vilas, J. Otón, R. Marabini, C. O. S. Sorzano, J. M. Carazo, ScipionTomo: Towards cryo-electron tomography software integration, reproducibility, and validation. Journal of Structural Biology 214, 107872 (2022).

48. J. M. de la Rosa-Trevín, A. Quintana, L. del Cano, A. Zaldívar, I. Foche, J. Gutiérrez, J. Gómez-Blanco, J. Burguet-Castell, J. Cuenca-Alba, V. Abrishami, J. Vargas, J. Otón, G. Sharov, J. L. Vilas, J. Navas, P. Conesa, M. Kazemi, R. Marabini, C. O. S. Sorzano, J. M. Carazo, Scipion: A software framework toward integration, reproducibility and validation in 3D electron microscopy. Journal of Structural Biology 195, 93–99 (2016).

49. S. Q. Zheng, E. Palovcak, J.-P. Armache, K. A. Verba, Y. Cheng, D. A. Agard, MotionCor2: anisotropic correction of beam-induced motion for improved cryo-electron microscopy. Nat Methods 14, 331–332 (2017).

50. S. Zheng, G. Wolff, G. Greenan, Z. Chen, F. G. A. Faas, M. Bárcena, A. J. Koster, Y. Cheng, D. Agard, “AreTomo: An integrated software package for automated marker-free, motion-corrected cryo-electron tomographic alignment and reconstruction” (bioRxiv, 2022); https://www.biorxiv.org/content/10.1101/2022.02.15.480593v1.

51. D. N. Mastronarde, S. R. Held, Automated tilt series alignment and tomographic reconstruction in IMOD. Journal of Structural Biology 197, 102–113 (2017).

52. J.-I. Agulleiro, J.-J. Fernandez, Tomo3D 2.0 – Exploitation of Advanced Vector eXtensions (AVX) for 3D reconstruction. Journal of Structural Biology 189, 147–152 (2015).

53. S. Wiedemann, R. Heckel, A deep learning method for simultaneous denoising and missing wedge reconstruction in cryogenic electron tomography. Nat Commun 15, 8255 (2024).

54. V. Kishore, V. Debarnot, A. Khorashadizadeh, R. D. Righetto, B. D. Engel, I. Dokmanić, Efficient reconstruction and denoising of cryo-ET data with end-to-end localized deep learning. arXiv arXiv:2501.15246 [Preprint] (2025). 10.48550/arXiv.2501.15246.

55. M. Chen, J. M. Bell, X. Shi, S. Y. Sun, Z. Wang, S. J. Ludtke, A complete data processing workflow for cryo-ET and subtomogram averaging. Nat Methods 16, 1161–1168 (2019).

56. D. Castaño-Díez, M. Kudryashev, M. Arheit, H. Stahlberg, *Dynamo*: A flexible, user-friendly development tool for subtomogram averaging of cryo-EM data in high-performance computing environments. Journal of Structural Biology 178, 139–151 (2012).

57. Z. Li, X. Liu, W. Chen, F. Shen, H. Bi, G. Ke, L. Zhang, Uni-Fold: An Open-Source Platform for Developing Protein Folding Models beyond AlphaFold. bioRxiv [Preprint] (2022). 10.1101/2022.08.04.502811.

58. A. Subramanian, L. Wang, T. Moss, M. Voorhies, S. Sangwan, E. Stevenson, E. H. Pulido, S. Kwok, R. J. Chalkley, K. H. Li, N. J. Krogan, D. L. Swaney, A. L. Burlingame, S. N. Floor, A. Sil, P. Walter, S. Mukherjee, A Legionella toxin exhibits tRNA mimicry and glycosyl transferase activity to target the translation machinery and trigger a ribotoxic stress response. Nat Cell Biol 25, 1600–1615 (2023).

59. P.-C. Hsu, B. M. H. Bruininks, D. Jefferies, P. Cesar Telles de Souza, J. Lee, D. S. Patel, S. J. Marrink, Y. Qi, S. Khalid, W. Im, CHARMM-GUI Martini Maker for modeling and simulation of complex bacterial membranes with lipopolysaccharides. J Comput Chem 38, 2354–2363 (2017).

60. W. L. Jorgensen, J. Chandrasekhar, J. D. Madura, R. W. Impey, M. L. Klein, Comparison of simple potential functions for simulating liquid water. J. Chem. Phys. 79, 926–935 (1983).

61. S. Nosé, A molecular dynamics method for simulations in the canonical ensemble. Molecular Physics 52, 255–268 (1984).

62. W. G. Hoover, Canonical dynamics: Equilibrium phase-space distributions. Phys. Rev. A 31, 1695–1697 (1985).

63. D. Van Der Spoel, E. Lindahl, B. Hess, G. Groenhof, A. E. Mark, H. J. C. Berendsen, GROMACS: fast, flexible, and free. J Comput Chem 26, 1701–1718 (2005).

64. W. Humphrey, A. Dalke, K. Schulten, VMD: visual molecular dynamics. J Mol Graph 14, 33–38, 27–28 (1996).

